# PIP_3_-mediated relief of autoinhibition licenses PDK1 autoactivation

**DOI:** 10.64898/2026.12.07.771854

**Authors:** Lucas Piëch, Sumire Antonioli, Lyle I. De Guzman, Andreas Winkler, Thomas A. Leonard

**Affiliations:** Max Perutz Labs, Medical University of Vienna, Dr. Bohr-Gasse 9, 1030, Vienna, Austria; Vienna BioCenter PhD Program, a Doctoral School of the University of Vienna and the Medical University of Vienna, A-1030 Vienna, Austria; Institute of Biochemistry, Graz University of Technology, Graz, Austria; BioTechMed-Graz, Graz, Austria

## Abstract

3-Phosphoinositide-dependent kinase 1 (PDK1) is a key signal transducer in the PI3K pathway, which regulates cellular growth and proliferation. Despite its designation as a master kinase that regulates several downstream effector kinases, it remains controversial how PDK1 activity itself is regulated. In this study, we elucidate how phosphatidylinositol-3,4,5-trisphosphate (PIP_3_) drives kinase activation by relieving PDK1 autoinhibition. We present a structural model of the autoinhibited conformation in which the Pleckstrin homology (PH) domain inhibits the kinase domain and demonstrate that single point mutations are sufficient to disrupt the inhibitory interface. We establish a direct mechanistic link between relief of autoinhibition and activation of PDK1 via a dual, but mutually exclusive role of the PH-kinase interdomain linker. Relief of autoinhibition liberates the linker from its autoinhibitory conformation, thereby promoting dimerization and activation of PDK1. We demonstrate that the autoinhibited conformation is sterically incompatible with membrane engagement, establishing a direct link between PIP_3_ binding and PDK1 activation. *In vitro* reconstitution of PDK1 activation on lipid nanodiscs demonstrates that autophosphorylation is strictly dependent on PIP_3_. In cells, we show that autoinhibited PDK1 is primarily cytoplasmic, while a constitutively active point mutant is localized to the plasma membrane. Our findings establish a mechanistic framework for the activation of PDK1 by PIP_3_ and provide a structural foundation for the development of more specific allosteric inhibitors with both chemical biology and therapeutic potential.

## Introduction

The phosphoinositide 3-kinase (PI3K) pathway regulates fundamental cellular processes, including growth, proliferation, survival, and metabolism. Given its implication in human diseases, components of this network represent attractive drug targets^1,2^. Upon activation of the pathway by growth factor or insulin stimulation, class I PI3Ks catalyze the phosphorylation of phosphatidylinositol-4,5-bisphosphate to phosphatidylinositol-3,4,5-trisphosphate (PIP_3_) in the plasma membrane. PIP_3_ recruits 3-phosphoinositide-dependent kinase 1 (PDK1), which plays an essential role in activating 23 reported downstream effector kinases belonging to the AGC kinase family, including the pro-growth and survival kinase Akt, positioning PDK1 at the apex of many signaling cascades^3^.

Although PIP_3_ is directly and specifically recognized by PDK1 via its Pleckstrin Homology (PH) domain^4,5^, thereby promoting the phosphorylation of colocalized substrates^4,6,7^, some reported substrates of PDK1 lack a dedicated PIP_3_-binding domain. Recruitment of those substrates has been proposed to be mediated by docking of hydrophobic motif to a hydrophobic pocket of PDK1, also referred to as the PDK1-interacting fragment (PIF) pocket^8–13^. PDK1 is widely believed to be unique among the 63 AGC kinases^14^ in lacking its own C-terminal hydrophobic motif^3^.

For efficient substrate phosphorylation, PDK1 must be phosphorylated in its activation loop on S241^15–17^. Phosphorylation of S241 is widely accepted to occur through *trans*-autophosphorylation, implying that PDK1 catalyzes its own activation^15,18^. Despite the essential role of PDK1^19,20^, however, it remains controversial whether autophosphorylation is subject to any regulation. In many cellular studies, constitutive phosphorylation of S241 has been observed, leading to the suggestion that PDK1 activation does not require any upstream signals^15,18,21–23^. Conversely, several studies have also reported that PDK1 activity can be increased by PI3K pathway stimulation or by mutations within PDK1 itself^24–28^. Establishing how PDK1 autophosphorylation is regulated would therefore benefit from further mechanistic in vitro reconstitution approaches.

Since *trans*-autophosphorylation is inherently a bimolecular reaction, homodimerization has been proposed as a prerequisite for the activation of PDK1^18,29^. Although evidence of dimerization exists^18,22,29–33^, a stable dimer has not been isolated in vitro in the absence of artificial dimerization tags. Consistent with a weak dimerization affinity, the intracellular dissociation constant of the dimer is reported to be 49 μM^34^. Insulin-induced autophosphorylation of S241 has been observed to reach completion within 10 minutes in cells^25^, despite the low cellular concentration of PDK1 in cells, estimated to be 1.3 nM^35^. A bimolecular autophosphorylation reaction relying solely on free diffusion is, therefore, incompatible with acute, high-fidelity signal transduction. Thus, dimerization and autophosphorylation of PDK1 most likely depend on PIP_3_-mediated local concentration of PDK1 at the plasma membrane.

PDK1 binds PIP_3_ via its C-terminal PH domain with an affinity in the nanomolar range^4,5^, and its translocation to the plasma membrane upon PI3K stimulation is well documented^6,21,22,28,32,36^. Beyond mediating colocalization via PIP_3_ binding, there is also evidence that the PH domain allosterically regulates PDK1 activity^26,29,33,36^. Previous work has proposed that PDK1 is maintained in an autoinhibited conformation via an intramolecular interaction between its PH and kinase domains^29^. Binding to PIP_3_ was proposed to release this autoinhibitory interaction and promote dimerization, thereby coupling PDK1 activation to PI3K pathway stimulation^29^. Deletion of the PH domain has been shown to result in increased autophosphorylation in vitro^26,29^, and PIP_3_ has been shown to directly activate substrate phosphorylation^29^. However, the precise molecular details of both the autoinhibited conformation and how PIP_3_-mediated relief of autoinhibition facilitates PDK1 autoactivation remain to be elucidated. To date, experimental high-resolution structures of PDK1 have been limited to individual domains^5,10^, leaving the structural basis of full-length PDK1 regulation elusive.

In this study we elucidated the mechanism underlying PH domain-mediated autoinhibition and PIP_3_-mediated autoactivation of PDK1. We provide an experimentally validated structural model of the autoinhibited conformation and show how relief of autoinhibition is directly linked to kinase activation via interdomain linker-mediated dimerization. We show that a recently identified hydrophobic motif in the linker^29^ allosterically influences ATP binding and catalytic activity, reminiscent of canonical hydrophobic motifs in other AGC kinases. As such, PDK1 does not lack a hydrophobic motif as previously believed. We demonstrate that relief of autoinhibition results in plasma membrane localization of PDK1, which we use to map the interactome of activated PDK1. Curiously, we find no significant evidence of reported PDK1 substrates, which raises fundamental questions about the signaling pathways that it regulates. The molecular insights into PDK1 autoinhibition we report provide a basis for the development of specific allosteric inhibitors that could be used to further investigate PDK1 biology.

## Results

### PDK1 is autoinhibited by its PH domain

A considerable body of work has concluded that PDK1 is a constitutively active kinase^15,21,23^. However, recent work has reported PH domain-mediated autoinhibition of PDK1^29^ and its activation by PIP_3_^16,29^. A mutation that could relieve autoinhibition would therefore represent an important proof-of-concept while also providing a tool with which to dissect the regulatory mechanisms underlying PDK1 activation. A single alanine to valine substitution in the *C. elegans* homolog of PDK1 has previously been shown to render the kinase hyperactive, resulting in PI3K-independent signaling and increased Akt phosphorylation^26,27,37^. Despite the cellular and organismal phenotype^37,38^, the molecular basis of mutant PDK1 hyperactivation is not understood. Since the equivalent mutation in human PDK1 (A277V) is surface exposed and distal to the catalytic pocket of the kinase domain, we speculated that its mutation might destabilize an inhibitory intramolecular interaction with the PH domain. We purified full-length, wild type PDK1 (PDK1^FL^ WT) and A277V (PDK1^FL^ A277V), recombinantly expressed in insect cells. All PDK1 constructs employed in this study (Figure 1A) are based on constructs that were previously shown to undergo stoichiometric activation loop phosphorylation on S241^29^. PDK1 variants were purified by affinity, ion-exchange and size-exclusion chromatography, and subjected to intact mass spectrometry to confirm their respective masses and complete dephosphorylation prior to assaying their kinase activity (Figure S1).

**Figure 1.**
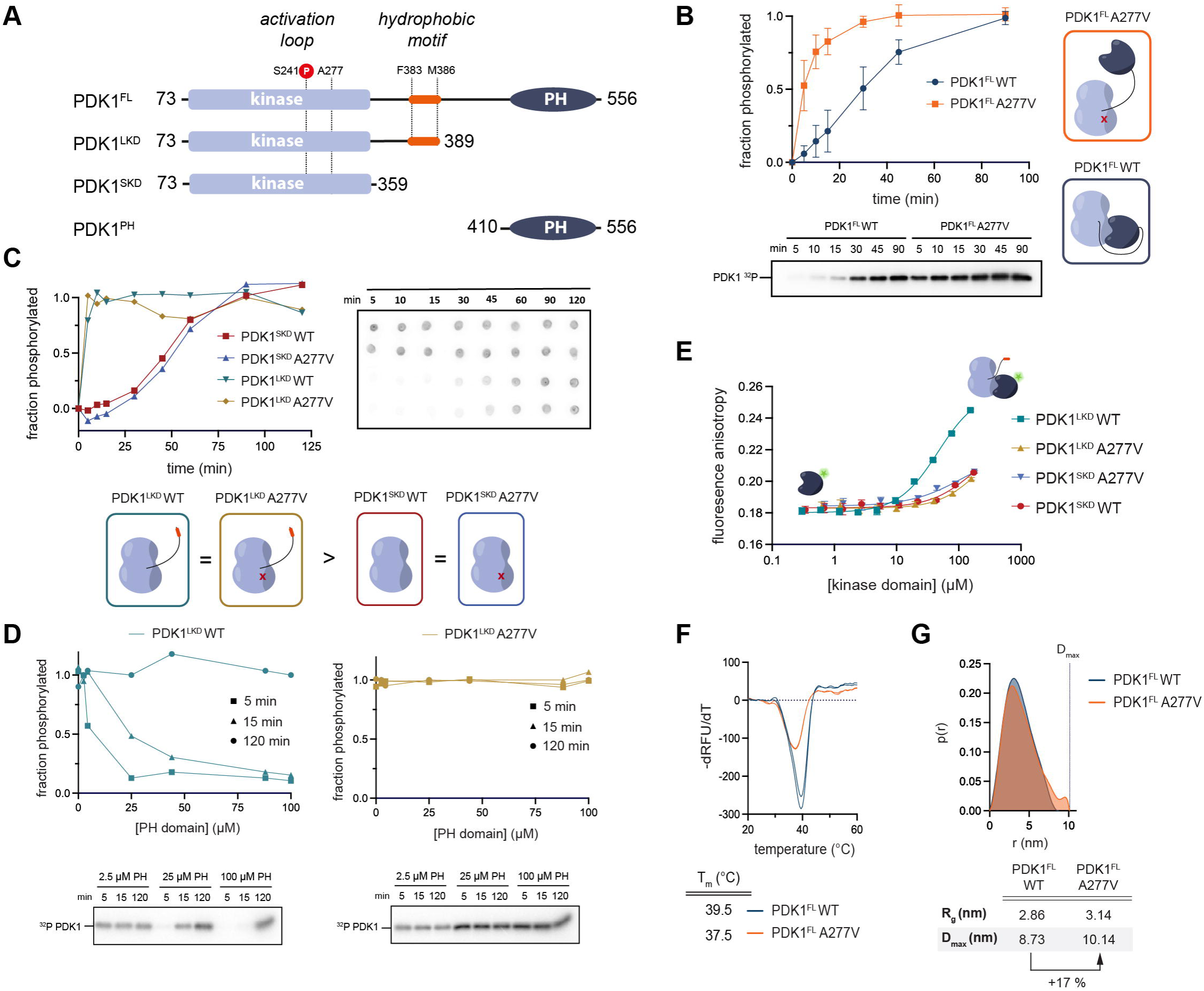
PDK1 is autoinhibited by its PH domain. A. Schematic overview of construct boundaries of PDK1 used in this study. FL = full-length; LKD = long kinase domain; SKD = short kinase domain; PH = PH domain). B. In vitro radiometric autophosphorylation assay of PDK1^FL^ WT (dark blue) and PDK1^FL^ A277V (orange) at 1 μM protein concentration. Below: exemplary radiograph. C. In vitro radiometric autophosphorylation assay of PDK1^LKD^ WT (teal), PDK1^LKD^ A277V (ochre), PDK1^SKD^ WT (red), and PDK1^SKD^ A277V (blue) at 1 μM protein concentration. Right: exemplary radiograph. D. In vitro radiometric autophosphorylation assay of PDK1^LKD^ WT (teal, left panel) and PDK1^LKD^ A277V (ochre, right panel) at 500 nM in the presence of varying PH domain concentrations (0, 2.5, 4.4, 25, 44, 88 or 100 μM). Phosphorylation levels were sampled after 5 (square), 15 (triangle) and 120 (circle) minutes. Below: exemplary radiograph. E. Binding of PDK1^LKD^ WT (teal), PDK1^LKD^ A277V (ochre), PDK1^SKD^ WT (red) and PDK1^SKD^ A277V (blue) to PDK1^PH^ measured by fluorescence anisotropy. Curves were fitted with one a site-binding model. For PDK1^LKD^ WT, a *K_D_* of 46.5 μM was obtained. F. Thermal stability of PDK1^FL^ WT (dark blue) and PDK1^FL^ A277V (orange) measured by differential scanning fluorimetry (DSF) and shown as negative first derivatives of the melting curves. Melting temperatures (T_m_) are indicated in the table below. G. Pair distribution function obtained from SEC-SAXS measurement of PDK1^FL^ A277V (orange) compared to published measurement^29^ of PDK1^FL^ WT (dark blue). Comparison of key parameters from SEC-SAXS measurements below.

The autophosphorylation kinetics of PDK1^FL^ WT and A277V were compared in an in vitro radiometric kinase assay (Figure 1B). A277V resulted in significantly faster autophosphorylation kinetics compared to wild type PDK1. To exclude the possibility that the faster autophosphorylation of A277V is simply due to an increase in intrinsic kinase activity, we compared the activities of wild type and mutant PDK1 constructs lacking the PH domain (Figure 1C). The kinase domain containing the kinase-PH interdomain linker (PDK1^LKD^) exhibited faster autophosphorylation kinetics than the kinase domain lacking the linker (PDK1^SKD^) due to the presence of an activating motif in the linker that stimulates autophosphorylation, consistent with previous findings^29^. However, the A277V mutation had no significant effect on the intrinsic kinase activity of either construct. This observation suggests that the activating properties of A277V are connected to the PH domain. To test whether the A277V mutation relieves an autoinhibitory influence of the PH domain, we compared the autophosphorylation kinetics of PDK1^LKD^ WT and PDK1^LKD^ A277V in the presence of exogenously added PH domain. Titration of increasing concentrations of the PH domain resulted in a clear inhibition of the autophosphorylation reaction for PDK1^LKD^ WT (Figure 1D, left panel). This inhibitory effect imposed by the PH domain was not observed for PDK1^LKD^ A277V, indicating that the mutation prevents autoinhibition (Figure 1D, right panel). A disruption of the kinase-PH domain interface should manifest in a reduction in the affinity between the two domains. The binding of the PH domain to different kinase domain constructs was therefore assessed by fluorescence anisotropy (Figure 1E). The PH domain binds to PKD1^LKD^ WT with a weak affinity (46.5 μM), whereas PKD1^LKD^ A277V resulted in a significant reduction in affinity, suggesting that A277V indeed disrupts the interaction with the PH domain. Intriguingly, deletion of the linker (PDK1^SKD^ WT) also abolished binding to the PH domain, pointing towards a role of the linker in stabilizing the autoinhibited conformation. Consistent with the disruption of the interface by A277V, PDK1^FL^ A277V has a reduced thermal stability compared to wild type PDK1 (Figure 1F). Size-exclusion chromatography coupled to small-angle X-ray scattering (SEC-SAXS) revealed that A277V promotes an increase in the radius of gyration and maximum particle dimension compared to wild type PDK1 (Figure 1G). Together, these findings are consistent with a model in which the A277V mutation activates PDK1 by relieving PH domain-mediated autoinhibition of its kinase domain.

### A structural model of the autoinhibited conformation

Since crystallization of PDK1^FL^ was unsuccessful, we predicted its structure using AlphaFold 3 (AF3)^39^. Despite clear experimental evidence of an interaction between the kinase and PH domains (Figure 1), AF3 failed to predict an interface with high confidence (Figure 2A). AlphaFold’s performance heavily depends on the quality, depth, and diversity of the multiple sequence alignment (MSA) from which coevolutionary information is extracted for inferring structural constraints^40^. Therefore, we assessed the quality of the MSA generated by default AF3. The MSA contains 38581 sequences of which only 5 % correspond to true PDK1 sequences. The remaining sequences correspond to either kinases lacking a PDK1-like PH domain (87 %) or to entries that lack a kinase domain entirely (8 %) (Figure 2B). Inclusion of these sequences in the MSA therefore likely obscures coevolutionary variance in the kinase-PH interface.

**Figure 2.**
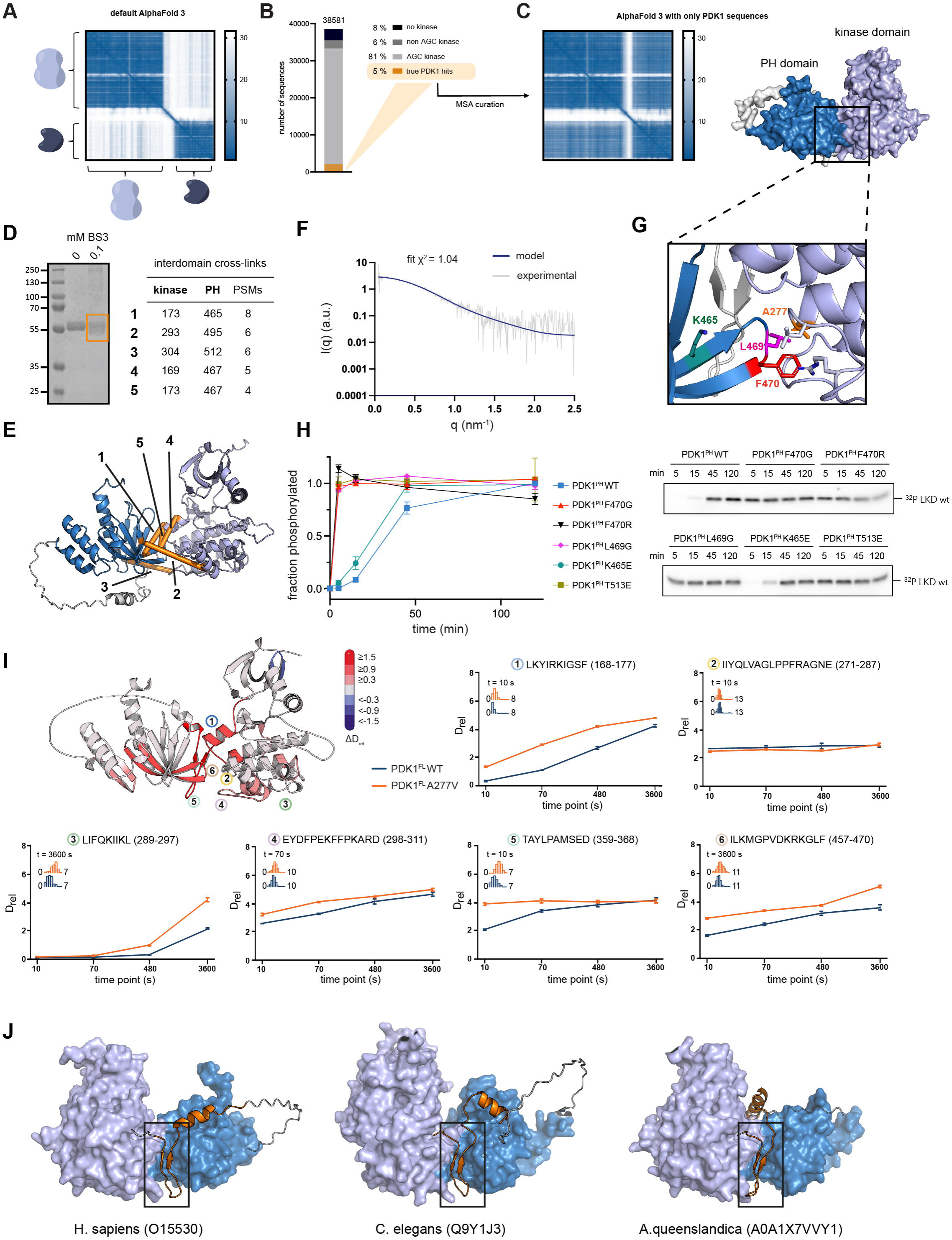
A structural model of the autoinhibited conformation. A. Typical predicted alignment error plot obtained from default AlphaFold 3 prediction of PDK1^FL^ WT. B. Analysis of InterPro annotations associated with entries (38581 in total) in multiple sequence alignment generated by default AlphaFold 3. Orange bar represents the fraction of true PDK1 hits as defined by presence of AGC-kinase (IPR050236) and PDK1-type PH domain (IPR033931). Light grey bar represents the fraction of entries containing AGC-kinase (IPR050236) but lacking PDK1-type PH domain (no IPR033931). Dark grey represents the fraction that has a kinase domain (IPR000719) but is not classified as an AGC-kinase (no IPR050236). Black represents the fraction that does not possess a kinase domain at all (no IPR000719). C. Predicted alignment error plot (left) and structure (right) of AlphaFold 3 prediction of PDK1 using a curated multiple sequence alignment containing only true PDK1 entries. D. In vitro cross-linking of PDK1^FL^ using BS3. Orange rectangle highlights the band corresponding to monomeric PDK1 that was excised for analysis by mass spectrometry. Most abundant interdomain cross-links identified by mass spectrometry are listed in the table. E. Cross-links from table in panel D were mapped onto structure (orange bars) obtained by AlphaLink using the very same cross-links as distance restraints. F. Fit of theoretical SAXS curve of AlphaFold model for autoinhibited PDK1 to published experimental scattering curve^29^. G. Interface of PH domain and kinase domain in the model of autoinhibited PDK1 from panel C. Key residues employed for mutagenesis studies are highlighted with different colors. H. In vitro radiometric autophosphorylation of PDK1^LKD^ WT at 500 nM in the presence of different PH domain mutants, each at 50 μM (except for PDK1^PH^ T513E which was at 27 μM due to limited solubility). Exemplary radiograph to the right. I. Difference in deuterium incorporation (ΔD_rel_) between PDK1^FL^ WT and A277V after 10 s of deuteration mapped onto the autoinhibited conformation model of PDK1. The coloring corresponds to the scale on the right. Selected peptides (color coded) are represented as numbered circles in the structure and their corresponding deuterium uptake profiles in PDK1^FL^ WT (blue) and PDK1^FL^ A277V (orange) are shown as D_rel_ plotted against each time point. The isotopic distribution at a specific timepoint is shown as an inset within each plot. J. Autoinhibited model of PDK1 orthologs highlighting the sequestration of the N-terminal region of the linker (orange). The structures of C. elegans and A. queenslandica were obtained by default AlphaFold 3 without any MSA curation.

To test the effect of MSA quality on the prediction, we subjected human PDK1 to a blast search against UniRef90 and prepared 11 MSAs of varying sequence depth using the top hits from the blast search (Figure S2A). With increasing sequence depth, the fraction of true PDK1 hits gradually decreased. The different MSAs were individually employed in AlphaFold predictions of PDK1 (Figure S2B and S2C). At low sequence depth (N < 200), AlphaFold failed to predict an interface between the kinase and PH domain (Figure S2B and S2C, red PAE plots). At medium sequence depth (500 < N < 10000) structural prediction converged on the same interface with high confidence (Figure S2B-D, blue PAE plots). At high sequence depth (N > 20000) AlphaFold failed again to predict an interface (Figure S2B and S2C, red PAE plots), replicating the default AlphaFold prediction. A reliable prediction therefore depends on the MSA being populated by true PDK1 homologs with sufficient sequence depth. Using a custom MSA filtered for InterPro domain annotations present in PDK1 (protein kinase domain IPR000719 and PDK1-type PH domain IPR033931), AlphaFold predicted an interface between the kinase and PH domain with high confidence (Figure 2C), potentially corresponding to the autoinhibited conformation of PDK1.

To experimentally validate the predicted interface, we performed cross-linking mass spectrometry (XL-MS) using bissulfosuccinimidyl suberate (BS3) (Figure 2D). The most abundant interdomain cross-links are compatible with the model. Prediction of PDK1 using AlphaLink^41^ with the experimentally derived cross-links as distance restraints resulted in the same kinase-PH domain interface (RMSD of 1.1 Å over 296 atoms) even without MSA curation (Figure 2E). The kinase-PH domain interface agrees with published data derived from hydrogen-deuterium exchange mass spectrometry (HDX-MS)^29,33^ and SAXS^29^ (Figure 2F). A277 is located at the center of the kinase-PH interface (Figure 2G). Consistent with a steric clash of A277V with the PH domain, umbrella sampling simulations revealed a 2 Å shift in the closed-state free-energy minimum and a reduced energetic cost of interface dissociation for the mutant (Figure S2E).

To further validate the model, we sought to identify mutations in the PH domain that would also relieve PDK1 autoinhibition. We assessed the ability of different PDK1^PH^ mutants to inhibit the autophosphorylation reaction of PDK1^LKD^ WT (Figure 2H). In contrast to PDK1^PH^ WT, PDK1^PH^ F470G/R and L369G completely abolished the inhibitory effect of the PH domain on the kinase domain, consistent with both residues forming extensive contacts with the kinase domain in the autoinhibited conformation (Figure 2G). PDK1^PH^ K465E exhibited a slight reduction in its inhibitory potential, consistent with its location further away from the interface (Figure 2G). It is noteworthy that PDK1^PH^ T513E (Figure S2F) exhibited lower solubility, suggesting that the mutation destabilizes the overall fold of the PH domain. In conclusion, when the input MSA reflects genuine evolutionary relationships to the query, at sufficient depth, AlphaFold converges on the correct, experimentally verifiable structure.

Finally, we sought an explanation for how the closed conformation of PDK1 prevents its activation. Unlike Akt and an ancestral TEC kinase, both of which also undergo PH domain-mediated autoinhibition^42,43^, the PH domain of PDK1 docks to a different surface of the kinase domain (Figure S2G), suggesting that PDK1 employs a distinct mechanism of PH domain-mediated autoinhibition. PDK1 has been suggested to undergo transient dimerization around its αG-helix in order to promote reciprocal activation loop phosphorylation of each protomer in *trans*^29^. Sterically, the autoinhibited conformation is still compatible with αG-mediated dimerization (Figure S2H), meaning that we still do not understand how the PH domain prevents PDK1 activation. To reveal the conformational changes associated with relief of autoinhibition, we compared the rates of hydrogen-deuterium exchange in PDK1^FL^ WT and PDK1^FL^ A277V by hydrogen-deuterium exchange coupled to mass spectrometry (HDX-MS). The rate of deuterium incorporation correlates with backbone stability and solvent accessibility, serving as a read-out of conformational dynamics. A277V resulted in increased deuterium incorporation in peptides surrounding the kinase-PH domain interface, corroborating the structural model (Figure 2I, S2I, Supplementary Table S1) and virtually replicated the changes observed when deleting the PH domain^29,33^. Intriguingly, the N-terminal region of the interdomain linker exhibited increased deuterium incorporation in A277V (Figure 2I, peptide TAYLPAMSED), consistent with sequestration of the linker in the autoinhibited conformation (Figure 2J). Given that the same structural arrangement of PDK1 is observed in species spanning more than 650 million years of evolution (Figure 2J), we propose that both autoinhibition and sequestration of the linker are ancestral features of PDK1. Since the linker contains a motif previously shown to promote PDK1 autophosphorylation^29^, PIP_3_-mediated displacement of the PH domain and liberation of the linker may promote PDK1 activation.

### The interdomain linker promotes PDK1 dimerization and ATP binding

The precise molecular mechanism underlying linker-mediated activation of PDK1 is still unknown. We observed that PDK1 lacking its PH domain (PDK1^LKD^ WT) exhibited a strong concentration-dependent shift in hydrodynamic radius by analytical size-exclusion chromatography (A-SEC) (Figure 3A-B). This concentration-dependent effect was significantly reduced by deleting the linker (PDK1^SKD^ WT) or by mutating the hydrophobic motif (PDK1^LKD^ HM; F383A/M386A). We speculated that the concentration-dependent shift arises due to transient dimerization and reflects an equilibrium between monomer and dimer in solution. Given its transient nature, however, the definitive detection of a dimer is technically challenging. We therefore chemically cross-linked PDK1^LKD^ WT with BS3 and subjected the sample to A-SEC (Figure 3C), giving rise to two discrete peaks. Analysis of the respective fractions by mass photometry revealed molecular weights of 72 kDa and 39 kDa (Figure 3D). Having unambiguously assigned the higher molecular weight band in SDS-PAGE to dimeric PDK1 (Figure 3E), we used its appearance upon BS3 cross-linking as a read-out for dimerization. We assessed the propensity for dimerization of PDK1^LKD^ WT, PDK1^LKD^ A277V, PDK1^LKD^ HM and PDK1^SKD^ WT (Figure 3F). Both mutation of the hydrophobic motif (PDK1^LKD^ HM) and deletion of the linker (PDK1^SKD^ WT) significantly impaired dimerization. These results suggest that the concentration-dependent shift in elution volume (Figure 3A-B) is indeed due to transient dimerization mediated by the hydrophobic motif in the linker. A277V did not affect dimerization of the kinase domain, in accordance with the observation that this mutation also does not modify its intrinsic kinase activity (Figure 1C). In summary, the hydrophobic motif within the kinase-PH linker promotes PDK1 dimerization.

**Figure 3.**
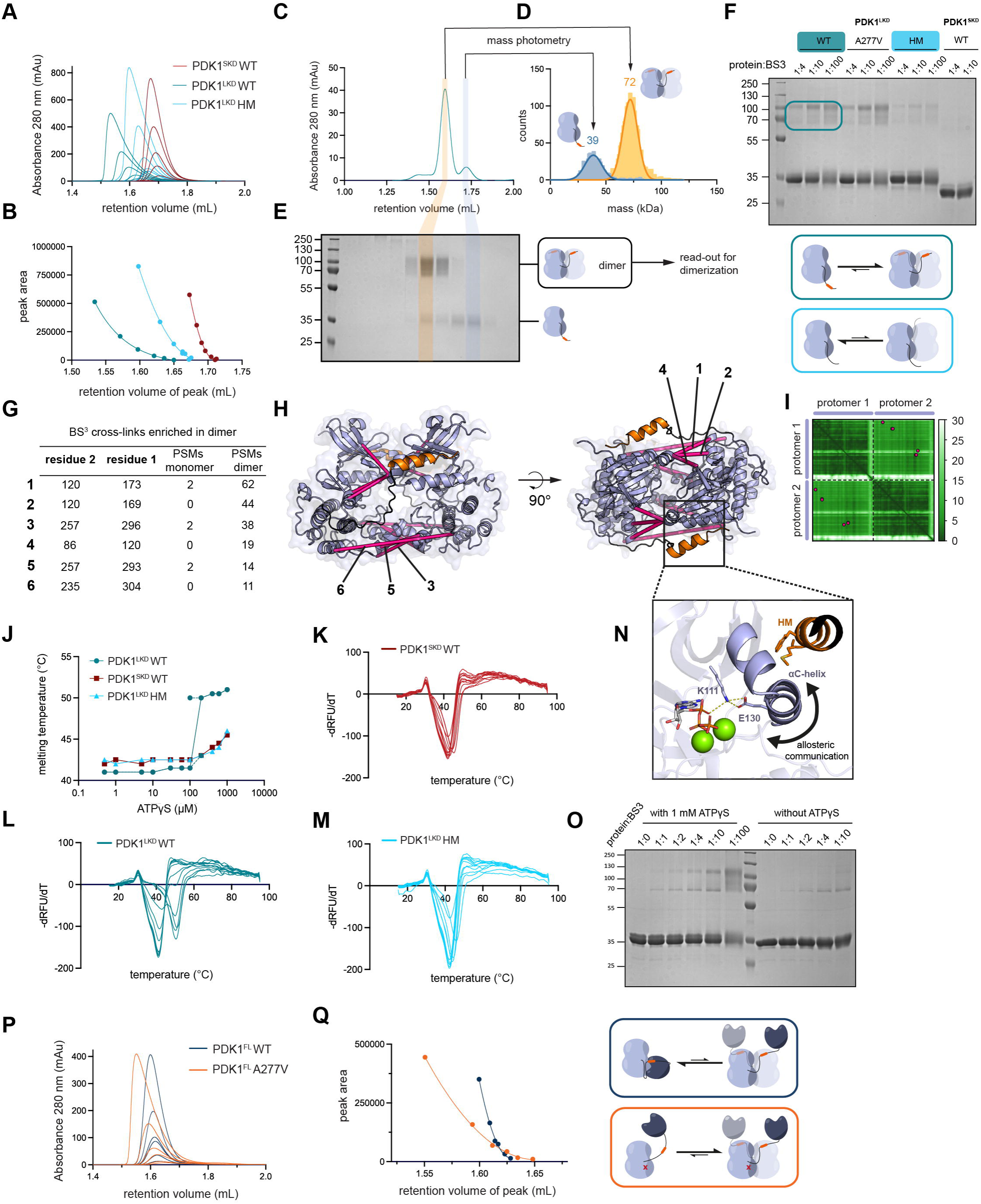
The linker promotes dimerization and ATP binding. A. Analytical size exclusion chromatography (A-SEC) analysis of PDK1^LKD^ WT (teal), PDK1^LKD^ HM (cyan) and PDK1^SKD^ WT (red) at varying protein concentrations with absorbance monitored at 280 nm. B. Retention volume of peak maximum in A as a function of the integrated peak area of the absorbance at 280 nm. C. A-SEC of PDK1^LKD^ WT after cross-linking with BS3. D. Mass-photometry of fractions highlighted in C. E. Fractions in C were analyzed by SDS-PAGE. F. SDS-PAGE of PDK1^LKD^ WT, PDK1^LKD^ A277V, PDK1^LKD^ HM and PDK1^SKD^ WT after in vitro cross-linking with BS3. Below: cartoon of the monomer-dimer equilibrium of PDK1^LKD^ WT (teal) and PDK1^LKD^ HM (cyan). G. Dimer-specific cross-links detected by XL-MS of PDK1^LKD^ WT using BS3 (teal box in panel F). H. PDK1^LKD^ dimer prediction using AlphaLink with distance restraints derived from XL-MS in panel G. Cross-links are mapped in pink onto the structure as bars and labeled with numbers according to panel G. The hydrophobic motif of PDK1 is highlighted in orange. I. Predicted alignment error plot of AlphaLink prediction in H. Cross-links are mapped in pink onto the predicted alignment error plot as circles. J. Melting temperatures derived from DSF measurements of PDK1^LKD^ WT (teal), PDK1^LKD^ HM (cyan) and PDK1^SKD^ WT (red) in the presence of varying ATPγS concentrations. K. Raw negative first derivatives of the melting curves for PDK1^SKD^ WT (red). L. Raw negative first derivatives of the melting curves for PDK1^LKD^ WT (teal). M. Raw negative first derivatives of the melting curves for PDK1^LKD^ HM (cyan). N. Docking of the hydrophobic motif of PDK1 (orange) into the PIF-pocket (opaque light blue) in panel H. The salt bridge formed between K111 and E130 required for nucleotide binding is highlighted with dashed lines. O. In vitro BS3 cross-linking of PDK1^LKD^ A277V in the presence or absence of 1 mM ATPγS. P. A-SEC analysis of PDK1^FL^ WT (dark blue) and PDK1^FL^ A277V (orange) at varying protein concentrations with absorbance monitored at 280 nm. Q. Left: Retention volume of peak maximum in P as a function of the integrated peak area of the absorbance at 280 nm. Right: cartoon of monomer-dimer equilibrium of PDK1^FL^ WT (dark blue) and PDK1^FL^ A277V (orange).

To gain further mechanistic insights into how the hydrophobic motif mediates dimerization, we analyzed the crosslinks in both the dimeric and monomeric species by mass spectrometry (Figure 3G, S3A). Crosslinks enriched specifically in the dimer were used as distance restraints for predicting the dimeric arrangement of PDK1^LKD^ using AlphaLink^41^. We obtained a high confidence model that satisfied the cross-link distance restraints (Figure 3H-I). The kinase domains form a face-to-face dimer centered around the αG-helix as previously proposed^29^. Interestingly, we also observed that the hydrophobic motif docks into the PIF pocket of the opposing kinase domain, providing a putative explanation for its ability to promote dimerization. The binding pose of the hydrophobic motif resembles the experimental structure of PDK1 kinase domain in complex with PIFtide^44^ - a canonical AGC kinase hydrophobic motif known to activate PDK1 against its substrates (Figure S3B)^9^. Given the reported allosteric communication between PIF pocket occupancy and nucleotide binding^45^, we measured the thermostability of PDK1 as a function of ATPγS concentration (Figure 3J). PDK1^SKD^ WT exhibited a gradual increase in the melting temperature (*T_m_*) at ATPγS concentrations higher than 100 μM, presumably due to nucleotide binding (Figure 3J, K). Intriguingly, the presence of the linker (PDK1^LKD^ WT) revealed a bimodal melting curve (Figure 3J, L) with a significant stabilization (Δ*T_m_* = +8.5 °C) occurring above 100 μM of ATPγS. This effect was abrogated in the hydrophobic motif mutant (Figure 3J, M), suggesting that the linker not only promotes dimerization but also affects nucleotide binding. Docking of the hydrophobic motif in other AGC kinases such as Akt has previously been shown to promote formation of a salt-bridge characteristic of the active conformation of protein kinases^46^, which in turn promotes nucleotide binding and catalysis. Since allostery is necessarily bi-directional (Figure 3N), we next assessed whether nucleotide binding also promotes dimerization of PDK1 by organizing the PIF pocket itself. As expected, ATPγS potentiated BS3-mediated cross-linking of PDK1^LKD^ A277V (Figure 3O), reinforcing the notion that bi-directional allosteric communication links hydrophobic motif binding with nucleotide binding^45^.

Finally, given that the linker required for dimerization is sequestered in the autoinhibited conformation (Figure 2I), we reasoned that relief of autoinhibition should promote dimerization. Indeed, PDK1^FL^ A277V exhibited a significantly stronger concentration-dependent shift in hydrodynamic radius compared to PDK1^FL^ WT (Figure 3P, 3Q). Together, these observations provide a direct mechanistic link between autoinhibition and activation of PDK1 via a dual role of the interdomain linker of PDK1. The linker stabilizes the autoinhibited conformation until PIP_3_ engagement, whereupon its liberation drives dimerization and allosteric activation of PDK1.

### Relief of autoinhibition is required for PIP_3_ binding

The autoinhibited conformation of PDK1 sequesters the PIP_3_ binding site of its PH domain in the interdomain interface, suggesting that the PH domain must first dissociate in order to permit binding. To investigate this, we performed molecular dynamics (MD) simulations of the PH domain in the presence of a PIP_3_-containing membrane, which resulted in a stable membrane-bound conformation after 30 ns (Figure 4A). Superposition of the autoinhibited conformation of PDK1^FL^ revealed a steric clash of the kinase domain with the membrane (Figure 4B), confirming that a conformational change is required for membrane binding. Consistent with the requirement for a conformational change, the affinity of the kinase-PH domain interaction is relatively weak (Figure 1E). Intriguingly, the binding of the PIP_3_ headgroup inositol-1,3,4,5-tetrakisphosphate (IP_4_), as well as a derivative called Hyg8^33^, is sterically compatible with autoinhibition (Figure 4C and 4D). Therefore, relief of autoinhibition can only be elicited by membrane-embedded PIP_3_.

**Figure 4.**
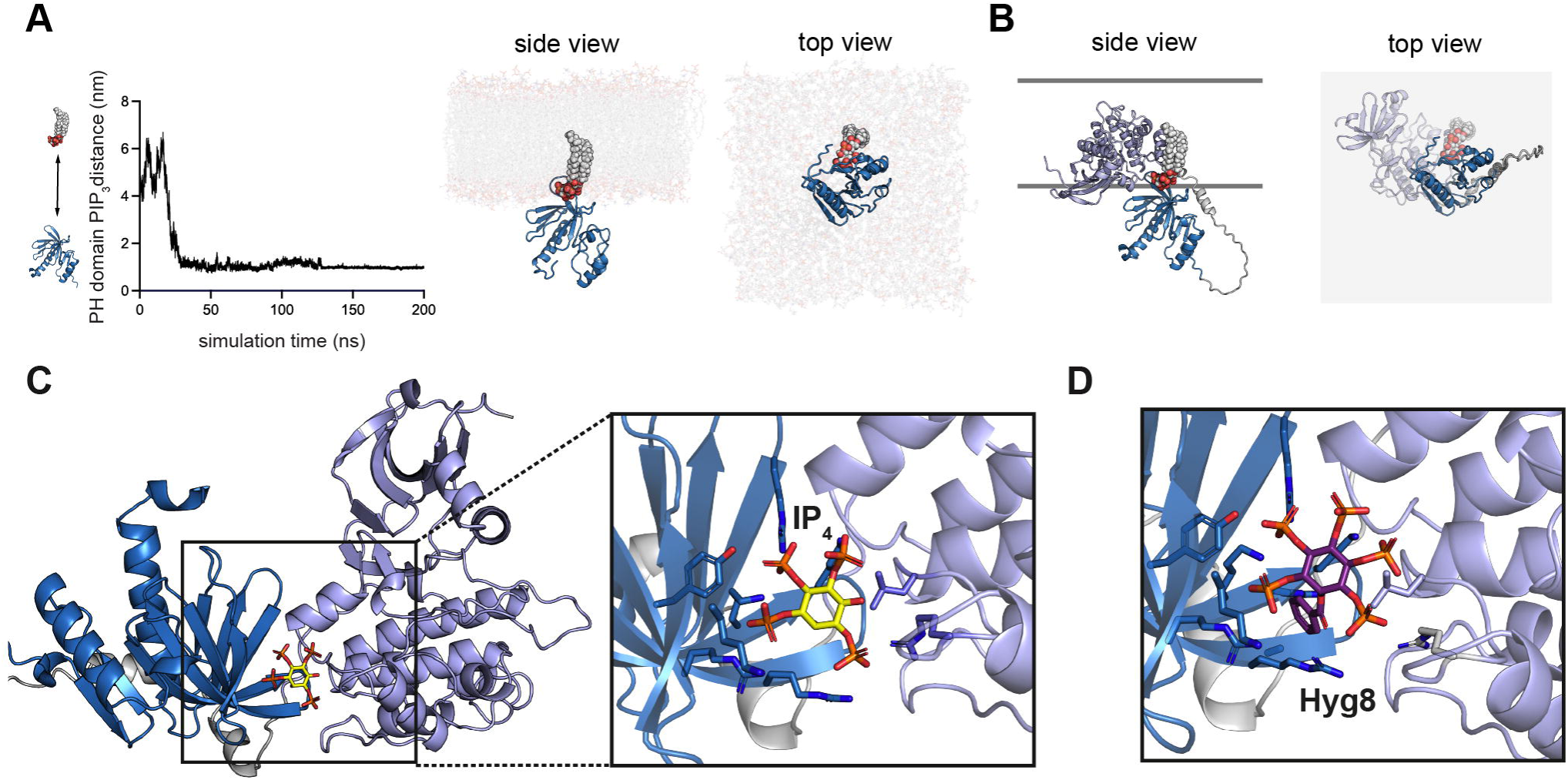
Relief of Autoinhibition is required for PIP_3_ binding. A. Molecular dynamics simulation of PH domain binding to PIP_3_ containing lipid bilayer. Left: distance of PH domain to PIP_3_ headgroup over time. Right: representative structure of PH domain bound to PIP_3_ after 200 ns of simulation. B. Superposition of PDK1^FL^ WT in its autoinhibited conformation onto the PH domain bound to PIP_3_ from MD simulation in panel A. C. AlphaFold 3 prediction of PDK1^FL^ WT with inositol(1,3,4,5)-tetrakisphosphate (IP_4_). D. AlphaFold 3 prediction of PDK1^FL^ WT with the polyphosphate inositol derivative Hyg8^33^.

### Reconstitution of PDK1 activation by PIP_3_ on lipid nanodiscs

We next sought to reconstitute relief of autoinhibition and activation of PDK1 by PIP_3_ in vitro using lipid nanodiscs (ND) (Figure 5A). We prepared ND containing 10 mol % PIP_3_ using circularized spMSP1D1^47^, which were then incubated with PDK1. All steps were monitored by A-SEC (Figure 5B). Complex formation was confirmed by a shift in hydrodynamic radius (Figure 5B-C), SDS-PAGE of the corresponding fractions (Figure 5D), and mass photometry (Figure 5E). Mass photometry revealed a mass distribution with discrete peaks in 56 kDa increments, indicating that the number of peaks corresponds to the number of PDK1 protomers bound per nanodisc. Since mass photometry requires nanomolar working concentrations, it is possible that concentrations were below the *K_D_* and that the stoichiometry may differ at higher concentrations. We therefore measured the affinity of PDK1 binding to PIP_3_-containing nanodiscs and control NDs lacking PIP_3_ using grating-coupled interferometry (Figure S4A). Steady-state equilibrium analysis revealed an apparent *K_D_* of 210 nM (Figure S4B, S4C).

**Figure 5.**
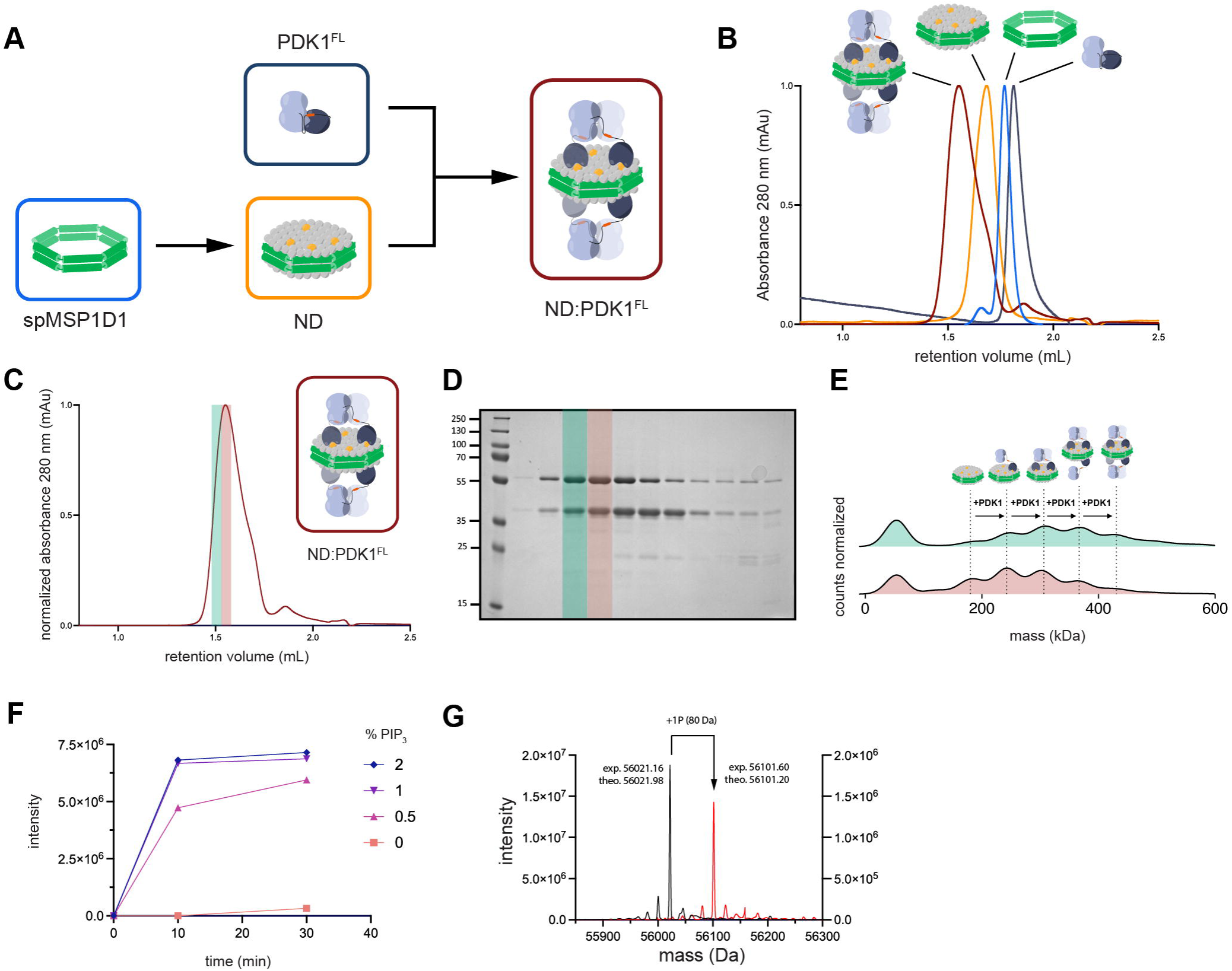
Reconstitution of PDK1 activation by PIP_3_ on lipid nanodiscs. A. Schematic overview of the reconstitution of PDK1:ND complexes. B. Monitoring of after each step in the reconstitution from panel A by A-SEC. Dark blue: PDK1^FL^ WT alone; blue: spMSP1D1 without lipids; orange: spMSP1D1 after lipid insertion with 10% PIP_3_; red: complex formation when combining nanodiscs with 10% PIP_3_ and PDK1^FL^ WT. Absorbance at 280 nm was normalized. C. A-SEC of PDK1:ND complexes. D. SDS-PAGE of fractions indicated in panel C. E. Mass photometry analysis of PDK1:ND complexes from the fractions indicated in C and D. The normalized mass distribution revealed discrete peaks separated by 56 kDa. F. Radiometric autophosphorylation assay of PDK1^FL^ WT at 50 nM in the presence of nanodiscs with varying PIP_3_ concentrations (0, 0.5, 1, and 2 %). G. Intact-mass spectrometry of PDK1^FL^ WT before (black, left y-axis) and after (red, right y-axis) activation by PIP_3_.

Having validated PDK1 binding, we next measured the autophosphorylation kinetics of PDK1 in the presence of nanodiscs containing increasing PIP_3_ (Figure 5F). Increasing PIP_3_ concentration up to 1 mol % resulted in dramatically faster autophosphorylation kinetics. Intact mass spectrometry of the reaction product revealed incorporation of a single phosphate, indicating that the reaction is highly specific (Figure 5G). It is noteworthy that the concentration of PDK1 used in the assay (50 nM) is an order of magnitude higher than the reported cellular concentration of PDK1 (1.3 nM)^35^. Autophosphorylation in the absence of PIP_3_ can be artificially potentiated by increasing the concentration of PDK1 10-fold, but PDK1 remains sensitive to PIP_3_ even under these conditions (Figure S4D). Importantly, autophosphorylation of PDK1^FL^ A277V is also potentiated by PIP_3_ (Figure S4E), indicating that both relief of autoinhibition and co-localization of two protomers on a PIP_3_-containing membrane are required for activation of PDK1.

### Relief of autoinhibition promotes plasma membrane localization of PDK1

Since A277V relieves autoinhibition, we speculated that PDK1^FL^ A277V may have a higher propensity to bind membranes than PDK1^FL^ WT. We therefore co-transfected PDK1^FL^ WT and A277V, tagged with EGFP and mCherry respectively, into HEK293 cells. Co-transfection ensured that both constructs were exposed to the same PIP_3_ pool within a cell. Cells were serum-starved overnight to deplete PIP_3_ and the subcellular localization of the co-transfected constructs was analyzed by confocal microscopy (Figure 6A). To avoid overexpression artifacts, the constructs were expressed from a weak promoter (HSV-TK). Under these conditions, PDK1^FL^ A277V was constitutively associated with the plasma membrane, indicated by two sharp peaks coincident with the cell boundaries in the intensity profile of the mCherry channel along a cross-section of multiple cells (Figure 6B, S5A). Conversely, PDK1^FL^ WT revealed a uniform, apparently cytoplasmic distribution. Relief of autoinhibition is therefore associated with persistent membrane binding, whereas the autoinhibited conformation is the prevailing cytosolic conformation.

**Figure 6.**
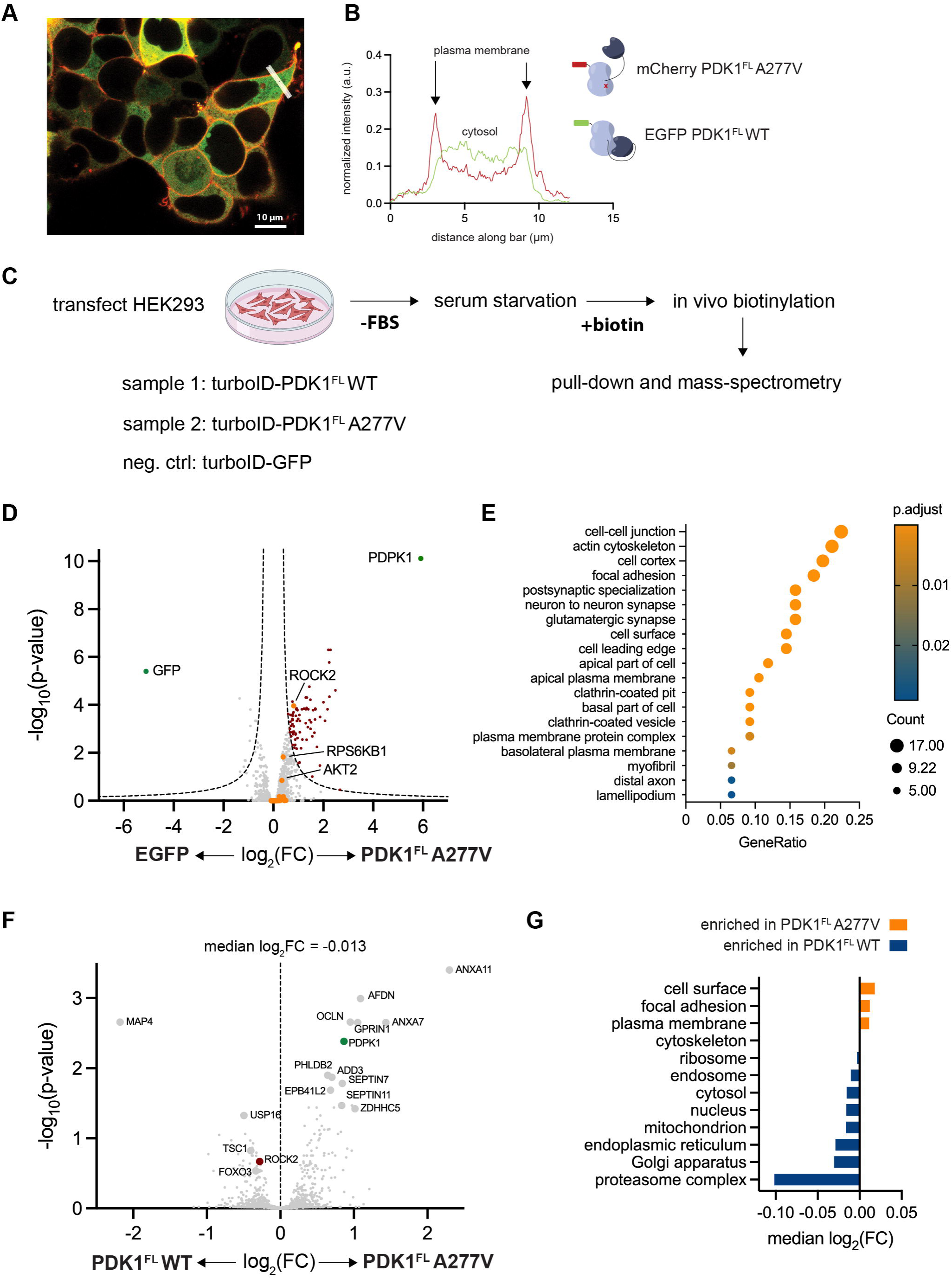
Relief of autoinhibition promotes plasma membrane localization of PDK1. A. Subcellular localization of EGFP tagged PDK1^FL^ WT (green channel) and mCherry tagged PDK1^FL^ A277V (red channel) in HEK293 cells under serum starvation conditions. B. Intensity profile of EGFP-PDK1^FL^ WT and mCherry-PDK1^FL^ A277V along bar in panel C. C. Experimental set-up of proximity labeling of PDK1. Before addition of biotin, cells were serum starved. D. Volcano plot displaying the enriched interactome of PDK1^FL^ A277V over the negative control EGFP after affinity pulldown of biotinylated proteins. The following AGC kinases are highlighted in orange: AKT1, AKT2, AKT3, RPS6KB1, RPS6KB2, SGK1, SGK2, SGK3, RPS6KA1, RPS6KA2, RPS6KA3, RPS6KA6, RPS6KA4, RPS6KA5, PRKCA, PRKCB, PRKCG, PRKCD, PRKCE, PRKCH, PRKCQ, PRKCI, PRKCZ, PKN1, PKN2, PKN3, and PRKACA. Red dots represent proteins meeting the enrichment criteria. E. Over-representation analysis of cellular component Gene Ontology (GO) terms for proteins meeting the enrichment criteria in PDK1^FL^ A277V. F. Volcano plot of relative enrichments for PDK1^FL^ A277V (log_2_FC > 0, right) or PDK1^FL^ WT (log_2_FC < 0, left). The dotted line represents the median log_2_FC of all proteins quantified. G. Median log_2_FC of all quantified proteins assigned to each cellular component GO-term in the data set comparing PDK1^FL^ A277V and PDK1^FL^ WT. Positive values (log_2_FC > 0, orange) indicate relative enrichment in PDK1^FL^ A277V whereas negative values (log_2_FC < 0, blue) indicate relative enrichment in PDK1^FL^ WT.

The differential subcellular localization of wild-type and mutant PDK1 offered a unique opportunity to map the changes in its interactome upon relief of autoinhibition. Although PDK1 has been reported to phosphorylate cytoplasmic substrates independent of PIP_3_^3^, phosphorylation of a substrate peptide in vitro has been shown to be promoted by PIP_3_ even when using activation loop phosphorylated PDK1, suggesting that PIP_3_-mediated relief of autoinhibition is also necessary for efficient substrate phosphorylation^29^. Unbiased mapping of the interactomes of membrane-associated and cytoplasmic PDK1 could therefore help reconcile these observations. To capture stable as well as transient interactions, we employed a proximity labeling approach (Figure 6C). Wild type PDK1 and PDK1 A277V were N-terminally fused to a promiscuous biotin ligase (turboID) and expressed under a weak promoter (HSV-TK) to minimize overexpression artifacts, with turboID-EGFP serving as a background control. N-terminal tagging has previously been shown to be compatible with homodimerization in live cells^22,34^. To replicate the differential localization (Figure 6A), we serum-starved the cells prior to inducing biotin-labeling. Biotinylated proteins were captured from the cell lysates with streptavidin-coated beads and analysed by mass spectrometry.

Approximately 9000 proteins were quantified in each experiment. 78 proteins in A277V and 16 proteins in WT surpassed our enrichment criteria relative to the EGFP control (Figure 6D, S6B). We first examined the data set for reported substrates of PDK1. Under serum starvation conditions most AGC kinases are absent from the proximal proteome of PDK1, except for RPS6KB1 and ROCK2 (Figure 6D, S6B). ROCK2 is not regulated by activation loop phosphorylation^48^ and is therefore likely enriched due to its co-localization at the plasma membrane. Consistent with S6K being the only enriched reported substrate, knock-out of PDK1^19^, knock-in of PDK1 PIF pocket mutants^13^, as well as specific inhibition of PDK1^49^ has been shown to impair S6K activation. Neither Akt1 nor Akt3 were significantly enriched in either compartment, while Akt2 approached but remained below the threshold criteria for PDK1^FL^ A277V. Prompted by the absence of reported substrates of PDK1 in either its membrane or cytosolic proximal proteomes, we performed an unbiased over-representation analysis of the enriched candidates, revealing a strong association of PDK1 with cell junctions, focal adhesions and the actin cytoskeleton (Figure 6E, S6C-D). Next, we compared the proteome of PDK1^FL^ A277V and autoinhibited PDK1^FL^ WT (Figure 6F). Due to higher expression levels of A277V (Figure S6D), enrichments in A277V relative to WT need to be treated with caution. Conversely, enrichments in WT over A277V are more conservative. Gene Ontology (GO) analysis revealed that the interactome of PDK1 WT is shifted towards non-plasma membrane compartments (Figure 6G), as expected for a predominantly cytoplasmic protein (Figure 6B). While the significance of enriched candidates in either WT or A277V will require dedicated follow-up studies, one key conclusion emerges from our dataset: the absence of most reported PDK1 substrate kinases in the interactomes of both membrane-bound and cytosolic PDK1.

## Discussion

In this study, we define the mechanism by which PDK1 transitions from an autoinhibited to an active state upon binding to PIP_3_, showing that the lipid acts by relieving autoinhibition (Figure 7). We derive a structural model of the autoinhibited conformation, identify the interface that maintains it, and show that single amino acid substitutions within this interface are sufficient to disrupt it. The interdomain linker connecting the PH and kinase domains mediates both autoinhibition and autoactivation, opposing functions that cannot be executed simultaneously. In the absence of PIP_3_, sequestration of the linker stabilizes the autoinhibited conformation via intramolecular contacts with the kinase and PH domains. Upon relief of autoinhibition by PIP_3_, the linker is released, driving dimerization and allosteric remodeling of the ATP-binding site. Since autoinhibited PDK1 cannot be accommodated at the membrane surface, PDK1 dimerization and activation are explicitly dependent on PIP_3_.

**Figure 7.**
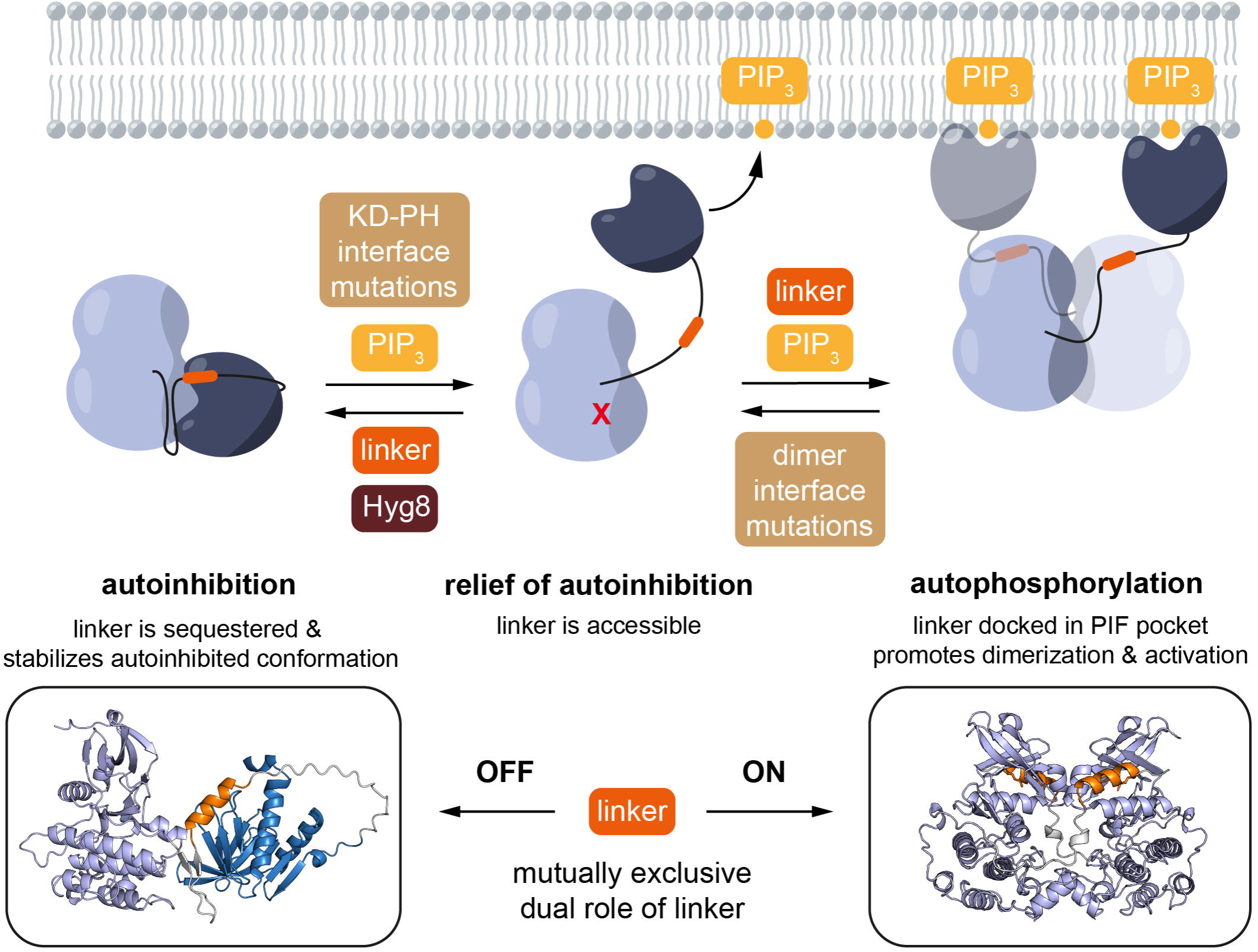
PIP_3_-mediated relief of autoinhibition licenses PDK1 autoactivation. PDK1 is autoinhibited by is PH domain. The linker packs against the kinase PH domain interface, thereby stabilizing the autoinhibited conformation. Relief of autoinhibition by PIP_3_ binding releases the linker, rendering its hydrophobic motif accessible. The liberated hydrophobic motif docks into the PIF pocket of a second protomer, thereby driving dimerization, ATP binding, acquisition of the active conformation, and activation loop autophosphorylation.

Autoinhibition is a recurring principle in kinase regulation^50^. The autoinhibited conformation of PDK1 presented here adds a new conceptual flavor of PH domain mediated autoinhibition. The PH domain inhibits autophosphorylation by sequestering a segment of the linker required for activation. The closest precedents with such a dual role element that has both activating and inhibiting properties are found outside the AGC kinase family: the SH2 domain in Abl kinase^51,52^ and the juxtamembrane segment in IRK^53,54^ mediate both inhibition and activation by stabilizing distinct conformations. In PDK1, the mutually exclusive roles of the linker represent an analogous switch with clearly defined on and off states. PIP_3_ binding shifts the switch towards the on state by releasing the linker from its inhibitory interaction with the PH domain.

How autoinhibited PDK1 senses PIP_3_ in the plasma membrane remains an open question. The PH domain of PDK1 must dissociate from the kinase domain in order to permit membrane binding. As such, the relatively weak affinity between the two domains would permit transient dissociation and PIP_3_ recognition, a conformational sampling mechanism that has previously been proposed for Akt^55^. Whether additional scaffolding factors might localize autoinhibited PDK1 to the membrane-proximal environment upon pathway stimulation is currently unknown. Such a factor would significantly increase the probability of PIP_3_ recognition in comparison to relying solely on diffusion. Upon liberation, the linker mediates dimerization and activation loop autophosphorylation of the kinase domain. Dimerization-dependent activation is an established regulatory mechanism in several kinase families^50^. While PDK1 is widely believed to undergo *trans*-autophosphorylation^18,29^ - strictly requiring dimerization – whether the reaction is inter- or intra-molecular has never been unambiguously determined. In fact, a kinetic study has suggested intramolecular *cis*-autophosphorylation of PDK1^16^. Notably, dimerization-stimulated *cis*-autophosphorylation, in which dimerization allosterically triggers intramolecular autophosphorylation, has recently been shown to be a more prevalent mechanism in kinase regulation than previously appreciated^56–59^. For PDK1, intramolecular *cis*-autophosphorylation would imply that docking of any hydrophobic motif into the PIF pocket of PDK1 could bypass the need to liberate PDK1’s own hydrophobic motif. Such a mechanism would explain why, counter-intuitively, the addition of exogenous hydrophobic motif peptides stimulates the activation of PDK1^9,60,61^, rather than impairing it by interfering with homodimerization. For a *cis*-autophosphorylation mechanism, a dedicated off state would then be needed to prevent spontaneous activation, a requirement satisfied by PDK1 autoinhibition presented in this study.

In addition to driving dimerization, the linker allosterically promotes ATP binding. We demonstrate that the linker functions analogously to canonical hydrophobic motifs of AGC kinases^3,11,46,62^, recapitulating the allosteric communication between the PIF pocket and the catalytic center^45^. Therefore, PDK1 does not lack a hydrophobic motif, as has long been assumed, but in fact possesses one whose availability is controlled by the conformation of the full-length protein. Since PDK1 is capable of its own activation via its hydrophobic motif, our findings raise the possibility that other AGC kinases may similarly exploit their hydrophobic motifs to facilitate autoactivation, rather than relying exclusively on phosphorylation by PDK1. In fact, autophosphorylation has previously been reported for other AGC kinases^63,64^.

The role of the PH domain in PDK1 as a negative regulator of kinase activity has largely been overlooked, in part because of the dependency of PDK1 activation on the linker. Consequently, PH domain deletion constructs which also lack the linker impair autophosphorylation in vitro^16,29^. Our model therefore offers a solution to the long-standing controversy of whether S241 phosphorylation of PDK1 is constitutive or regulated. Activation of PDK1 is strictly dependent on PIP_3_, which is required to release its own hydrophobic motif. However, this PIP_3_ dependency can be artificially overcome by increasing the protein concentration to supraphysiological levels, as expected for a reaction that depends on dimerization. Studies involving overexpressed PDK1 or GST-tagged constructs^65^ should therefore be interpreted with caution. Indeed, overexpression of PDK1 has been shown to increase GLUT4 translocation in the absence of insulin, exceeding the levels observed in insulin-stimulated cells with endogenous PDK1^24^. The autoinhibited conformation described here provides the mechanistic basis for the stimulation-dependent increase in S241 phosphorylation that has been observed at endogenous expression levels^25^. Additionally, our model provides a structural framework for revisiting previously characterized mutations that alter downstream signaling of PDK1. A mutant of PDK1, K465E, which disrupts PIP_3_ binding^5^, still exhibits residual activation of Akt in mice, which led to the suggestion that PIP_3_ binding is dispensable for viability^66^. However, K465E also weakens PH domain-mediated inhibition, thereby alleviating the strict requirement for PIP_3_ binding. Conversely, the activating phosphomimetic mutant T513E may disrupt autoinhibition both directly, as a consequence of its role in stabilizing the linker, and indirectly via destabilization of the PH domain fold, evidenced by its reduced solubility at higher concentrations. While the phenotype of several PDK1 variants can be rationalized with the structural model, the impact of other reported post-translational modifications, such as neddylation^67^, ubiquitination^68^, or SUMOylation^69,70^, on PDK1 autoinhibition remains to be elucidated.

Beyond its biochemical regulation, our findings provide insights into the spatial organization of PDK1 signaling. We demonstrate that autoinhibited PDK1 resides predominantly in the cytosol, whereas relief of autoinhibition promotes membrane localization. Neither membrane-bound nor cytosolic PDK1 significantly enriches previously reported AGC kinase substrates by proximity labeling under conditions of serum starvation. Instead, PDK1 appears to associate with cellular structures involved in cell adhesion and cytoskeletal organization, such as cell junctions and focal adhesions. This is in line with previous reports linking PDK1 to focal adhesion regulation^71^, cell migration^72–74^ and development^20^. These observations suggest that the designation of PDK1 as the upstream kinase for all 23 AGC kinases warrants further investigation, and that PDK1 may regulate other, currently unknown signaling pathways.

Finally, the autoinhibited conformation of PDK1 represents a unique target for the development of allosteric inhibitors. Certain inositol polyphosphate derivatives have been shown to result in decreased Akt phosphorylation by selectively binding to the PH domain of PDK1^33,75,76^. In particular, Hyg8 has been shown to inhibit PDK1 phosphorylation of a substrate Akt peptide only in the presence of the PH domain, which we here attribute to stabilization of the autoinhibited conformation^33^. HDX-MS analysis of full-length PDK1 in the presence or absence of Hyg8 phenocopies our HDX-MS results when comparing autoinhibited with constitutively active PDK1. Specifically, the regions that are protected in PDK1^FL^ WT compared to A277V are the same regions that are protected when adding Hyg8. In contrast to ATP-competitive inhibitors^49,77^, small molecules that stabilize the unique autoinhibited conformation of a protein kinase are expected to be considerably more specific, with obvious therapeutic benefits. Inhibition of PDK1 has been shown to sensitize cells to apoptotic signals^77^ and to enhance the efficacy of PI3K or MEK inhibitors^78–80^. The biochemical and structural characterization of PDK1 autoinhibition presented here therefore represents an important step towards the development of more specific inhibitors.

## Materials and Methods

### Radiometric Kinase Assays

Dephosphorylated proteins were used for all assays, as confirmed by intact mass spectrometry (Figure S1). All radiometric autophosphorylation assays were performed using radiolabeled [γ^32^P]ATP (Hartman Analytic) at 21 °C in 50 mM Tris pH 7.4, 100 mM NaCl, 2% glycerol, 1 mM TCEP and 200 μM MgCl_2_. Reactions were initiated by addition of ATP supplemented with radiolabeled [γ^32^P]ATP at a 100:1 ratio, yielding a final ATP concentration of 100 μM and a final protein concentration of 1 μM, unless stated otherwise. At each time point, 10 μL aliquots of the reactions were withdrawn and quenched in 2 μL of 0.5 M EDTA and 3 μL 5x SDS Loading Dye. The samples were separated by SDS-PAGE using a 12% gel to remove non-incorporated radiolabeled ATP. The gel was washed three times for 10 min in water, dried under vacuum, and exposed to a phosphor screen overnight. Radioactive signals were detected using an Amersham Typhoon phosphorimager and quantified in ImageJ. The phosphorylation plateau was assigned to incorporation of a single phosphate per protein molecule, as previously confirmed by intact mass spectrometry^29^.

For comparison of PDK1^LKD^ WT and PDK1^LKD^ A277V, and PDK1^SKD^ WT and PDK1^SKD^ A277V, the reactions were quenched by addition of 2 uL of 0.5 M EDTA and the samples were dotted onto a 0.45 μM nitrocellulose membrane (Cytiva). The membrane was washed three times for 5 min in 75 mM phosphoric acid prior exposure to a phosphor screen overnight.

For PDK1^PH^ WT titration assays, autophosphorylation was performed at a final concentration of 500 nM PDK1^LKD^ WT or A277V in the presence of varying PDK1^PH^ WT concentrations. Prior to initiating the reaction, PDK1^LKD^ was pre-incubated PDK1^PH^ WT for 30 min at room temperature, otherwise the autophosphorylation assay was performed as describe above with time points taken at 5, 15 and 120 min. For titration of PDK1^PH^ mutants, the final concentrations were 500 nM of PDK1^LKD^ WT and 50 μM of respective PDK1^PH^ mutant, with the exception of PDK1^PH^ T513E, which was 27 μM due to limited solubility at higher concentrations. Time points were taken at 5, 15, 45 and 120 min.

For kinase assays in the presence of nanodiscs, PDK1^FL^ WT was preincubated with crude nanodisc preparations containing varying PIP_3_ concentrations (0, 0.5, 1, and 2.0 %) for 30 min prior to addition of ATP and MgCl_2_. Final concentration of PDK1^FL^ WT was either 50 nM or 500 nM, while the concentration of nanodiscs was kept constant at 0.5 μM.

### Fluorescence Anisotropy

PDK1^PH^ Q540C was labelled with maleimide-Atto488 (ATTO-TEC) as previously reported^42,55^. In brief, PDK1^PH^ Q540C at 80 μM in 50 mM HEPES pH 7.4, 100 mM NaCl, 1 mM TCEP was incubated with 1.3 molar equivalents of dye for 2 h at room temperature. Unreacted dye was removed by size-exclusion chromatography using a Superdex 75 Increase 10/300 GL column equilibrated in assay buffer (50 mM Tris pH 7.4, 100 mM NaCl, 2% glycerol and 1 mM TCEP). Successful labeling was confirmed by intact mass spectrometry (Figure S1N). For fluorescence anisotropy measurements, PDK1^SKD^ and PDK1^LKD^ constructs were serially diluted in assay buffer containing 400 nM labeled PDK1^PH^ Q540C. Measurements were performed using a FS5 Spectrofluorometer (Edinburgh Instruments) in a QS High Performance cuvette (Hellma) at 21 °C. Excitation and emission wavelengths were set to 501 nm and 523 nm respectively, with excitation and emission bandwidths of 5 nm and an integration time of 1 s. Binding curves were fitted with a specific binding model containing Hill slope and offset to estimate binding affinities.

### In Vitro Cross-Linking with BS3

PDK1^LKD^ and PDK1^SKD^ constructs were buffer exchanged into 50 mM HEPES pH 7.6, 100 mM NaCl, 1 mM TCEP using Zeba^TM^ Spin Desalting columns (7K MWCO, Thermo Scientific). All cross-linking reactions were performed at a protein concentration of 15 μM and room temperature. Proteins were incubated with varying molar ratios of BS3 (protein:BS3; 1:0, 1:1, 1:2, 1:4, 1:10, 1:100) for 45 min, in the presence or absence of 1 mM ATPγS and 2 mM MgCl_2_. Cross-linking efficiency was assessed by SDS-PAGE using 12% gels. For analysis of cross-linked protein by gel-filtration, PDK1^LKD^ WT was incubated with 300 μM BS3 in the presence of 1 mM ATPγS and 2 mM MgCl_2_. The reaction was quenched by adding Tris pH 7.4 to a final concentration of 50 mM. The sample was subsequently subjected to size-exclusion chromatography using a Superdex 200 3.2/300 column equilibrated in 50 mM HEPES pH 7.6, 100 mM NaCl, 1 mM TCEP. Fractions were analyzed by mass photometry and SDS-PAGE.

### Cross-linking Coupled to Mass Spectrometry (XL-MS)

PDK1^LKD^ WT was buffer exchanged into 50 mM HEPES pH 7.6, 100 mM NaCl, 1 mM ATPγS, 2 mM MgCl_2_, 1 mM TCEP using Zeba^TM^ Spin Desalting columns (7K MWCO, Thermo Scientific). Cross-linking was performed at a protein concentration of 15 μM using 300 μM BS3 for 45 min at room temperature. The reaction was quenched by adding Tris pH 7.4 to a final concentration of 50 mM. The sample was separated on a 12% SDS-PAGE gel, and the monomeric and dimeric band were excised for mass spectrometry. For PDK1^FL^ S241A, cross-linking was performed at a protein concentration of 7 μM in 50 mM HEPES pH 7.6, 150 mM NaCl, 0.25 mM ATP, 0.5 mM MgCl_2_ using 100 μM BS3 for 30 min at room temperature. Following quenching and separation on a 12% SDS-PAGE gel, only the monomeric band was excised for mass spectrometry. Continued in supplementary methods.

### Hydrogen-Deuterium Exchange coupled to Mass Spectrometry (HDX-MS)

HDX-MS experiments were performed as described previously^81^. Additional helpful details can be found in a published protocol^82^. Briefly, deuteration buffer (20 mM HEPES pD 7.5, 100 mM NaCl, 1 mM TCEP) was used for 1:20 dilutions of PDK1^FL^ WT and PDK1^FL^ A277V (stock concentrations of ∼60 µM). Samples were incubated at 20 °C and 20 pmol samples withdrawn after 10, 70, 480 and 3600 s. Deuterium incorporation was quenched by mixing with an equal volume of of ice-cold quench buffer (200 mM ammonium formate, 1.5 M urea, pH 2.6), immediately snap-frozen in liquid nitrogen and stored until analysis. Each time point was measured in triplicate. Continued in supplementary methods.

### Analytical Size Exclusion Chromatography (A-SEC)

A-SEC runs were performed on columns connected to an Aekta Pure with Micro configuration (Cytiva). All proteins were centrifuged at 21,000 x *g* and 4 °C for 10 min prior injection. Injection series of PDK1^FL^ WT, PDK1^FL^ A277V, PDK1^LKD^ WT, PDK1^LKD^ HM and PDK1^SKD^ WT to monitor concentration-dependent peak elution was performed on a Superdex 200 3.2/300 column (Cytiva), equilibrated in 50 mM Tris pH 7.4, 100 mM NaCl, 1 mM TCEP. Samples were injected at varying concentrations while keeping the injection volume and flow rate constant at 50 μL and 0.05 μL/min, respectively. Peak elution was monitored by absorbance at 280 nm and the volume corresponding to the maximum absorbance observed was used to define the peak retention volume. The peak area was obtained by integrating over the absorbance at 280 nm. The curves in Figure 3B were obtained by fitting quadratic functions.

### Fluorescence Microscopy

HEK293 cells were cultured in Dulbecco’s Modified Eagle Medium (DMEM; Gibco) supplemented with 10% fetal bovine serum (FBS; Sigma-Aldrich) and Pen/Strep (Fisher Scientific). N-terminally EGFP-tagged PDK1^FL^ WT and mCherry-tagged PDK1^FL^ A277V were cloned into the pBiT1.1-C [TK/LgBiT] backbone and co-transfected at equimolar ratios using Lipofectamine 3000 (Invitrogen) according to the manufacturer’s instructions. At 24 h post-transfection, the medium was removed, cells were washed once with PBS (Gibco), and serum-free DMEM was added. Cells were incubated for 20 h before microscopy imaging (20 h). Immediately before imaging, medium was replaced with FluoroBrite DMEM (Gibco). Cells were imaged on an LSM-980 laser-scanning confocal microscope (Zeiss) mounted on an inverted Axio Observer.Z1/7 stand (Zeiss) and equipped with a Plan-Apochromat 63x/1.4 Oil DIC M27 objective (Zeiss). EGFP was excited at 488 nm, and mCherry was excited at 561 nm. Regions of interest were acquired at a scan zoom of 1.5x as single confocal sections at a resolution of 1024 x 1024 pixels. Image processing and analysis were performed using ImageJ.

### Proximity-labeling coupled mass spectrometry

Proximity biotinylation was performed in HEK293 cells using N-terminally TurboID-tagged PDK1^FL^ WT, PDK1^FL^ A277V, and EGFP. The constructs were cloned into the pBiT1.1-C [TK/LgBiT] backbone respectively and transfected using polyethyleneimine (PEI) at 3:1 (PEI:plasmid) molar ratio. At 24 h post-transfection, the medium was changed to serum-free DMEM, and cells were incubated for 20 h. To initiate proximity labeling, biotin was added to the medium at a final concentration of 500 μM and cells were incubated for 60 min at 37 °C. Cells were harvested by trypsinization, washed once with PBS, and subjected to two freeze-thaw cycles in liquid nitrogen. Cell pellets were resuspended in lysis buffer (50 mM HEPES pH 7.4, 150 mM NaCl, 0.5 mM TCEP, 1x protease inhibitor cocktail (Sigma), 50 nM benzonase (purified in-house), 2 mM benzamidine, 2 mM MgCl_2_, 0.25% CHAPS). Lysates were incubated at 4 °C for 60 min while rotating and subsequently clarified by centrifugation at 21,000 x *g* and 4 °C for 15 min. The supernatants were transferred to MagReSyn® Strepavidin beads (Resyn Bioscience) and incubated at room temperature for 3 h. The beads where washed three times with wash buffer (50 mM HEPES pH 7.4, 150 mM NaCl, 0.5 mM TCEP), snap-frozen in liquid nitrogen, and stored at -70 °C until proteolytic digest for analysis by mass spectrometry. The experiment was performed in triplicates for each construct. Continued in supplementary methods.

## Data Availability

Mass spectrometry data has been deposited on the to the ProteomeXchange Consortium via the PRIDE^83^ partner repository with the following dataset identifiers: PXD088070 for XL-MS of PDK1^LKD^ WT, PXD088069 for XL-MS of PDK1^FL^ S241A, and PXD088128 for proximity-labeling. All additional information required is available from the corresponding author upon request.

## Acknowledgements

The authors would like to thank the Max Perutz Labs Mass Spectrometry Facility for proteomics analyses, in particular Dr. Dorothea Anrather and Dr. Weiqiang Chen. LC-MS measurements were performed using the Vienna BioCenter Core Facilities (VBCF) instrument pool. The authors thank Philipp Pelzmann for technical assistance with HDX-MS data collection and the VBCF Protein Technologies core facility for providing technical support, reagents, and helpful discussions. AlphaFold 3 predictions were performed on the Life Science Compute Cluster (LiSC) of the University of Vienna. This work was funded by FWF Principal Investigator grants P36212 and P36724 to T.A.L., FWF doctoral program grant W1261 to T.A.L., and a Max Perutz PhD Fellowship to L.P.

## Author Contributions

L.P. conceived, designed and executed all biochemical, cell biological and computational experiments. S.A. performed the cell culture and pull-down experiments for AP-MS analyses. L.P., L.I.D. and A.W. analyzed and visualized HDX-MS data. T.A.L. collected SAXS data. A.W. and T.A.L. obtained funding for the work. L.P. and T.A.L. conceived the study.

