## Supplementary Information for "PIP_3_-mediated relief of autoinhibition licenses PDK1 autoactivation"

[*]Correspondence: thomas.leonard@meduniwien.ac.at


**Contents:**


Supplementary Figures 1-5

Supplementary Table 1

Supplementary Materials and Methods

Supplementary References

### Supplementary Figures

#### S1. Mass spectra of all constructs employed in this study.

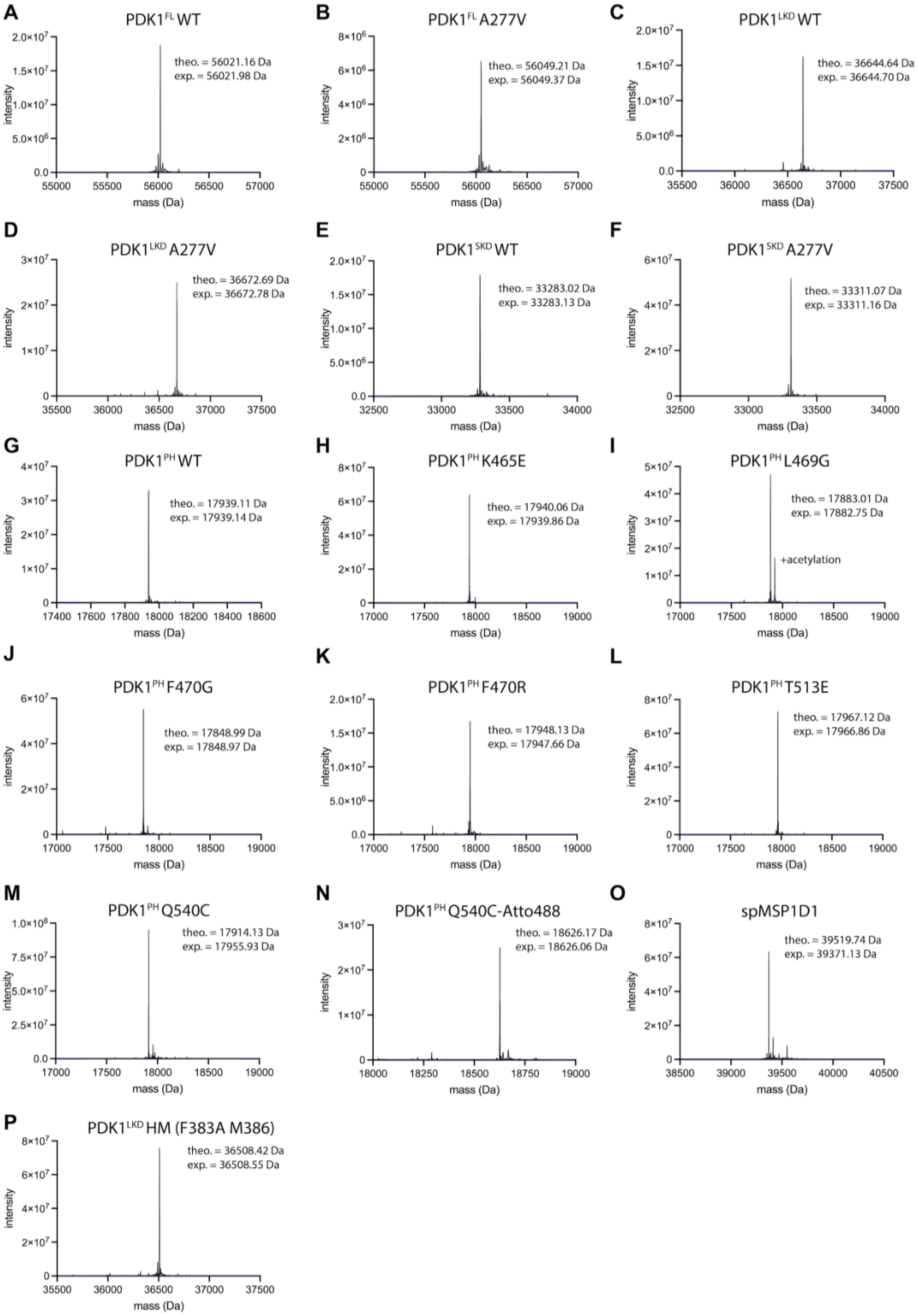


A. Mass spectrum of purified PDK1$^{FL}$ WT.
B. Mass spectrum of purified PDK1$^{FL}$ A277V.
C. Mass spectrum of purified PDK1$^{LKD}$ WT.

D. Mass spectrum of purified $PDK1^{LKD}$ A277V.
E. Mass spectrum of purified $PDK1^{SKD}$ WT.
F. Mass spectrum of purified $PDK1^{SKD}$ A277V.
G. Mass spectrum of purified $PDK1^{PH}$ WT.
H. Mass spectrum of purified $PDK1^{PH}$ K465E.
I. Mass spectrum of purified $PDK1^{PH}$ L469G.
J. Mass spectrum of purified $PDK1^{PH}$ F470G.
K. Mass spectrum of purified $PDK1^{PH}$ F470R.
L. Mass spectrum of purified $PDK1^{PH}$ T513E.
M. Mass spectrum of purified $PDK1^{PH}$ Q540C.
N. Mass spectrum of $PDK1^{PH}$ Q540C conjugated to maleimide-Atto488.
O. Mass spectrum of purified spMSP1D1 with isopeptide bond.
P. Mass spectrum of purified $PDK1^{LKD}$ HM (F383A M386A).

### S2. A structural model of the autoinhibited conformation.

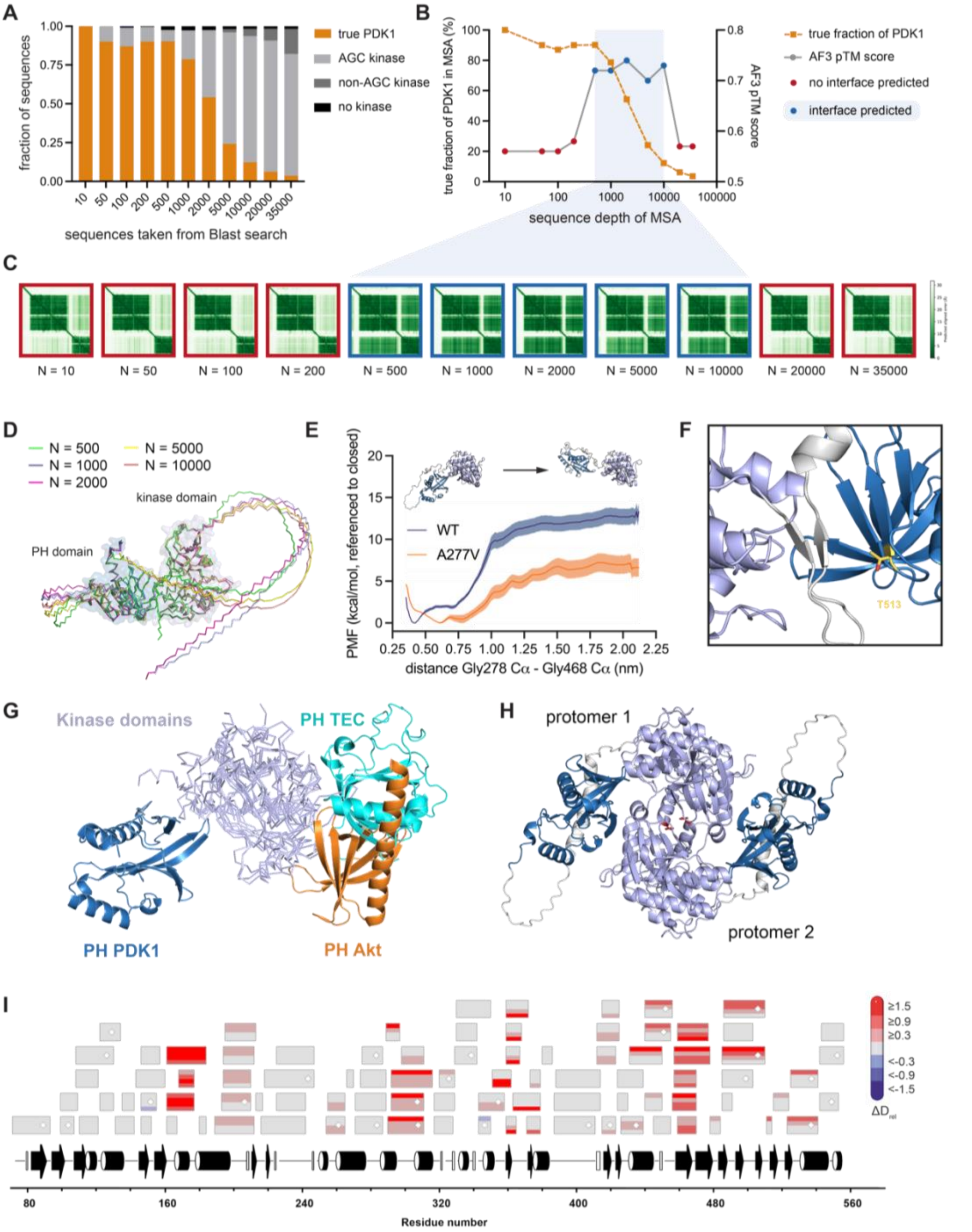


A. Analysis of BLAST search results with human PDK1 as the query against the UniRef90 database. Increasing numbers (10 to 35000) of top-ranking sequences from BLAST were classified according to their InterPro domain annotations. The sequences were classified into four categories: true PDK1 homologues containing both a kinase and PDK1-like PH domain (orange); AGC kinases lacking a PH domain (light grey); kinases not belonging to the AGC kinase family (dark grey); and sequences entirely lacking a kinase domain (black). The bar chart shows the relative abundance of each category among the selected top-ranking sequences.

B. Impact of MSA on AlphaFold prediction of PDK1. The fraction of true PDK1 hits (orange, dotted line) is plotted against the number of sequences included in the MSA and the resulting AF3 pTM score (grey line).

C. PAE plots of each prediction in panel B. Red rectangle indicates prediction lacking a high-confidence interface between the kinase and PH domain. Blue rectangle indicates a high-confidence prediction of the interdomain interface.

D. Superposition of best ranked models from panel C, highlighting model convergence on the same interdomain interface. Transparent surface indicates the position of the kinase and PH domain.

E. Free energy profile of opening of the autoinhibited conformation derived from umbrella sampling molecular dynamics simulations. Potential of mean force (PMF) plotted against the distance between G278 on the kinase domain and G468 on the PH domain.

F. Location of T513 in the autoinhibited conformation.

G. Comparison of PH domain-mediated autoinhibition in PDK1 (dark bue), Akt (orange), and a TEC kinase from *Monosiga brevicollis* (cyan). The structures were superimposed over their respective kinase domains (light blue). For Akt an experimental structure was used (PDB 7APJ). For PDK1 and TEC experimentally validated AlphaFold models were used. Disordered regions and domains other than kinase and PH domains are hidden for clarity.

H. Face-to-face arrangement of $PDK1^{FL}$ dimer prediction centered around Y288 (red).

I. Peptide map plot of all analyzed peptides and the corresponding $\Delta D_{rel}$ between $PDK1^{FL}$ WT and A277V shown in bars for each time point (10, 70, 480, and 3600 s; from bottom to top). The bars are colored according to the scheme on the right, with blue indicating reduced deuterium uptake and red indicating increased deuterium uptake relative to the WT. $MS^2$-verified peptides are marked with a diamond. The corresponding secondary structure assignment (DSSP) is displayed below the peptide map.

### S3. The interdomain linker promotes PDK1 dimerization and ATP binding.

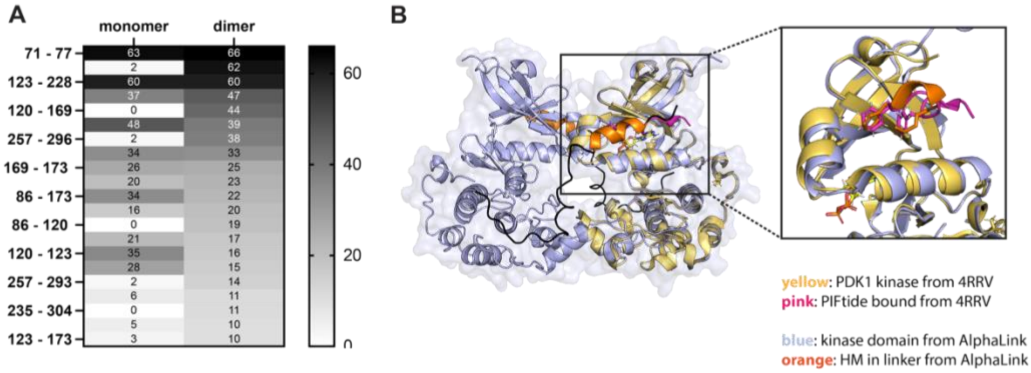



A. Cross-linking mass spectrometry (XL-MS) analysis of $PDK1^{LKD}$ WT. Cross-link abundances in both the monomeric and dimeric states are ranked by peptide spectrum matches (PSM) in the dimer. Dimer specific cross-links are highlighted in blue.

B. Comparison of the docking of the hydrophobic motif in PDK1 to the crystal structure of PIFtide-bound PDK1. Left: superposition of PDK1 bound to PIFtide (yellow, PDB 4RRV) with the model of the $PDK1^{LKD}$ dimer derived from AlphaLink (blue). Right: close-up view of the hydrophobic motifs of PDK1 (orange) and PIFtide (pink).

### S4. Reconstitution of PDK1 activation by $PIP_3$ on lipid nanodiscs

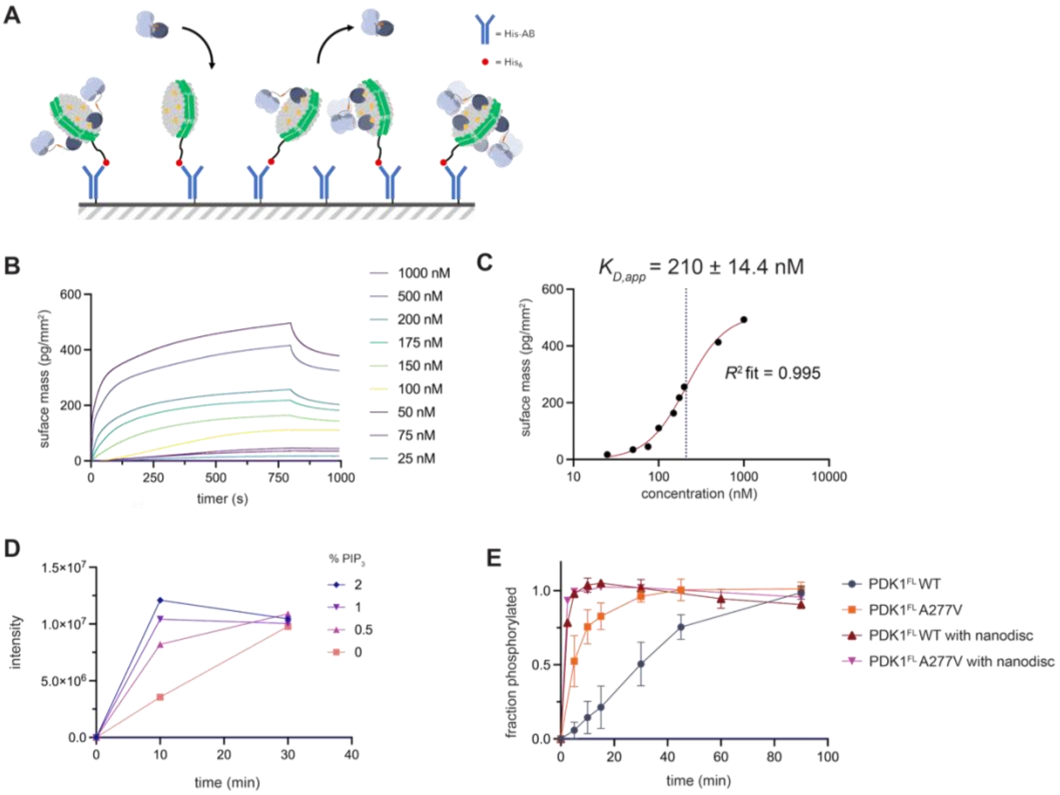


A. Schematic representation of the experimental setup employed to assess binding of PDK1 to $PIP_3$ containing nanodiscs using grating-coupled interferometry.

B. Binding of PDK1 to $PIP_3$-containing nanodiscs. Reference-subtracted sensorgrams across varying PDK1 concentrations.

C. Equilibrium binding curve of PDK1 to $PIP_3$-containing nanodiscs revealing an apparent $K_{D,app}$ of 210 nM.

D. Radiometric autophosphorylation assay of $PDK1^{FL}$ WT at 500 nM in the presence $PIP_3$-containing nanodiscs.

E. Comparison of autophosphorylation kinetics of $PDK1^{FL}$ WT and A277V in presence (red and magenta) or absence (dark blue and orange) of nanodiscs containing 10% $PIP_3$.

### S5. Relief of autoinhibition promotes plasma membrane localization of PDK1

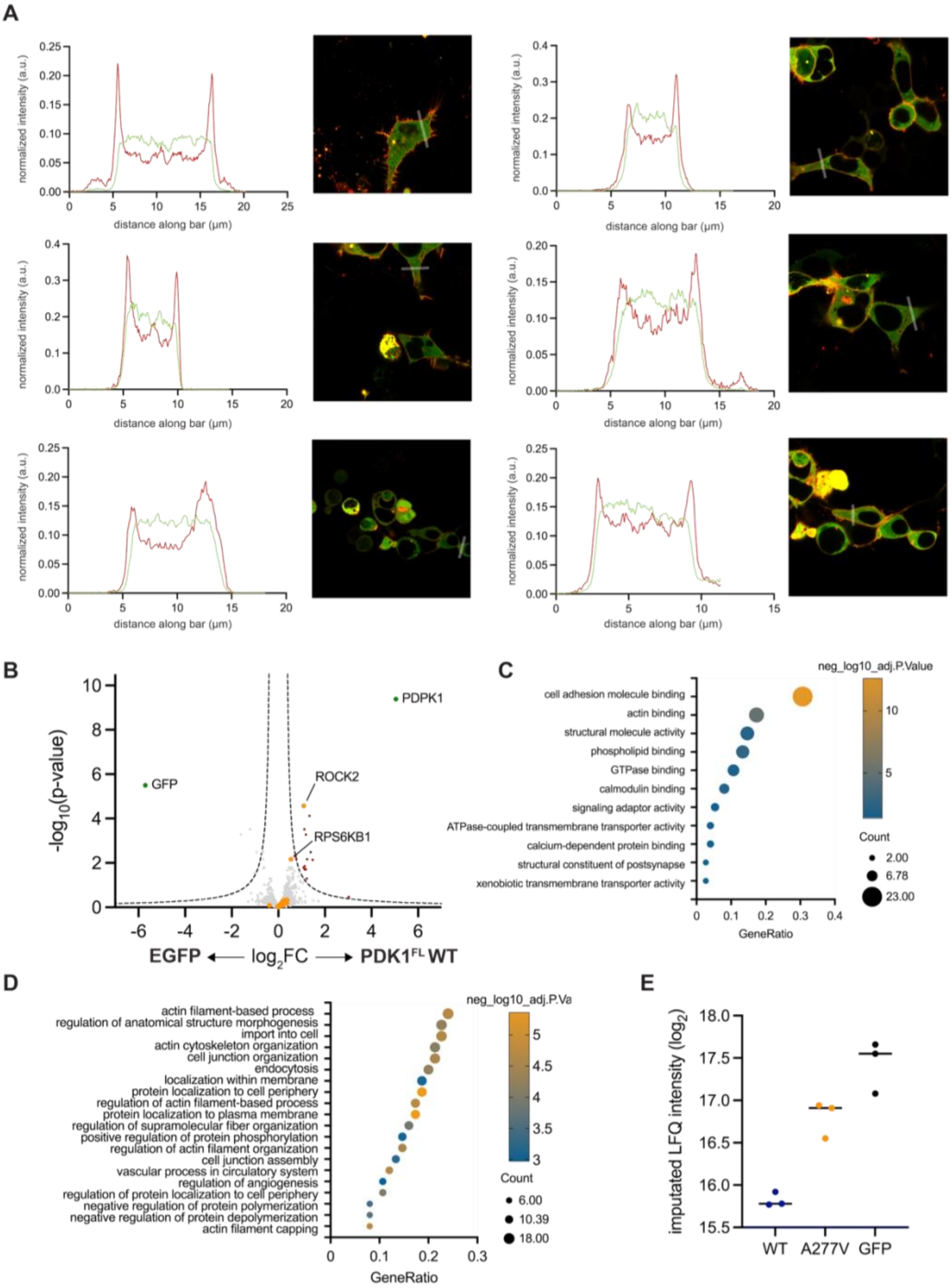



A. Subcellular localization of co-transfected EGFP-$PDK1^{FL}$ WT and mCherry-$PDK1^{FL}$ A277V under serum starvation. Six representative fields of view are shown with the intensity profile of individual cells, as indicated with the white bar.

B. Volcano plot displaying the enriched interactome of $PDK1^{FL}$ WT over the negative control EGFP after affinity-pulldown on biotinylated proteins. The following AGC kinases are highlighted in orange: AKT1, AKT2, AKT3, RPS6KB1, RPS6KB2, SGK1, SGK2, SGK3, RPS6KA1, RPS6KA2, RPS6KA3, RPS6KA6, RPS6KA4, RPS6KA5, PRKCA, PRKCB, PRKCG, PRKCD, PRKCE, PRKCH, PRKCQ, PRKCI, PRKCZ, PKN1,

PKN2, PKN3, and PRKACA. Red dots represent proteins meeting the enrichment criteria.

C. Over-representation analysis of molecular function GO-terms with proteins meeting the enrichment criteria in $PDK1^{FL}$ A277V.

D. Over-representation analysis of biological function GO-terms with proteins meeting the enrichment criteria in $PDK1^{FL}$ A277V.

E. Comparison of detected BirA expression level in the different samples ($PDK1^{FL}$ WT, $PDK1^{FL}$ A277V, and GFP).

### Supplementary Tables

#### Table S1. HDX-MS dataset statistics for the shown datasets according to the conventions of the HDX-MS community

| | **$PDK1^{FL}$ WT** | **$PDK1^{FL}$ A277V** | **common peptides** |
| --- | --- | --- | --- |
| HDX reaction details | 20 mM HEPES, 100 mM NaCl, 1 mM TCEP, pD =7.0, 20 °C | | |
| HDX time course (s) | 10, 70, 480, 3600 | | |
| HDX control samples | unlabeled $PDK1^{FL}$ WT | unlabeled $PDK1^{FL}$ A277V | |
| Back-exchange (mean / IQR) | not measured | | |
| # of Peptides | 117 | 127 | 91 |
| Sequence coverage | 95% | 98% | 94% |
| Average peptide length / Redundancy | 13.0/3.2 | 13.0/3.4 | 14.0/2.6 |
| Replicates (technical) | 3 | 3 | |
| Repeatability (average SD for each time point) | 0.03, 0.10, 0.14, 0.17 | 0.06, 0.06, 0.07, 0.07 | |
| Significant differences in HDX | ΔHDX > 0.3 D | | |

### Supplementary Materials and Methods

#### Protein Expression and Purification

##### *Insect cell expression and purification of $PDK1^{FL}$, $PDK1^{LKD}$ and $PDK1^{SKD}$ constructs*

All PDK1 constructs are derived from *Homo sapiens*. $PDK1^{FL}$ (73-556), $PDK1^{SKD}$ (73-359), and $PDK1^{LKD}$ (73-389) were expressed in *Spodoptera frugiperda* (Sf9) insect cells and purified as previously reported with minor modifications[1]. All mutants were generated by site-directed mutagenesis. Cells were harvested by centrifugation at 4000 x *g* and 4 °C for 30 min and snap-frozen in liquid nitrogen. The pellet derived from 1 L expression culture was lysed in 100 mL lysis buffer (50 mM Tris 7.4, 150 mM NaCl, 1 mM TCEP, 2% glycerol, 2 mM benzamidine, 1 mM $MgCl_2$, 0.25% CHAPS, 50 nM benzonase (purified in-house), 1x protease inhibitor cocktail (Sigma P8849)) by gentle stirring for 1 h at 4 °C. The lysate was clarified by centrifugation at 39,000 x *g* and 4 °C for 45 min. The supernatant was transferred to 3 mL glutathione sepharose beads (Cytiva), pre-equilibrated in buffer A (50 mM Tris pH 7.4, 100 mM NaCl, 1 mM TCEP, 0.25% CHAPS) and incubated for 3 h at 4 °C while rotating. The beads were washed three times with buffer A, three times with buffer B (50 mM Tris pH 7.4, 300 mM NaCl, 1 mM TCEP, 0.25% CHAPS) and three times with buffer A. The beads were resuspended in buffer A containing 1 mM $MnCl_2$ and supplemented with 3C protease and lambda-phosphatase (both purified in-house) for overnight cleavage and dephosphorylation at 4 °C. The cleaved protein was separated from the beads using a gravity column (Bio-Rad), diluted in buffer $Q_A$ (50 mM Tris pH 7.4, 1 mM TCEP) to a final NaCl concentration of 50 mM, and supplemented with 1 mM EDTA and 0.1 X protease inhibitor cocktail (Sigma P8849). The sample was loaded onto a 5 mL HiTrap Q HP column (Cytiva) pre-equilibrated in buffer $Q_A$. The flow-through was collected, concentrated, and injected onto a S200 10/300 GL column (Cytiva) pre-equilibrated in 50 mM Tris pH 7.4, 100 mM NaCl, 2% glycerol, 1 mM TCEP. Fractions containing the protein were pooled, concentrated, and stored at -70 °C.

##### *Bacterial expression and purification of $PDK1^{PH}$ and MSP1D1 constructs*

$PDK1^{PH}$ (408-556) and spMSP1D1 constructs were expressed in *E. coli* BL21 STAR cells. $PDK1^{PH}$ constructs were cloned into a pGST parallel vector with an N-terminal GST-tag followed by a TEV cleavage site. All $PDK1^{PH}$ mutants were generated by site-directed mutagenesis. The spMSP1D1 sequence was derived from a plasmid obtained from AddGene (ID: 173482)[2] and cloned into a pET28a vector with an N-terminal $His_6$ tag followed by a 3C cleavage site. For expression, cells transformed with plasmid were grown in LB medium supplemented with the appropriate antibiotic (100 µg/mL ampicillin for $PDK1^{PH}$ or 100 µg/mL kanamycin for spMSP1D1) at 37 °C and 180 rpm until an $OD_{600}$ of 0.6 was reached. Protein expression was induced with 0.2 mM IPTG and cultures were incubated overnight at 20 °C and 180 rpm. Cells were harvested by centrifugation at 4,000 × *g* for 30 min and snap-frozen in liquid nitrogen. For $PDK1^{PH}$ purifications, cell pellets were resuspended in 50 mM Tris pH 7.4, 150 mM NaCl, 2% glycerol, 1 mM TCEP, 1 mM EDTA, 1 mM EGTA, 1 mM $MgCl_2$, 50 nM benzonase (purified in-house), 1 mM PMSF, and 2 mM benzamidine. For spMSP1D1 purification, pellets were resuspended in 50 mM Tris pH 8.0, 400 mM NaCl, 5% glycerol, 1 mM $MgCl_2$, 0.25% CHAPS, 5 mM imidazole, 2 mM DTT, and 50 nM benzonase. Lysates were sonicated on ice three times at 50 % for 3 min with on/off pulses of 1 sec and clarified by centrifugation at 39,000 x *g* and 4 °C.

For $PDK1^{PH}$ purifications, the clarified lysate was loaded onto glutathione sepharose beads (Cytiva), pre-equilibrated in buffer A. The beads were washed in buffer A, buffer B, and buffer A, three times each. The protein was cleaved on the beads overnight by addition of TEV protease (purified in-house) and eluted from the beads with a gravity column (Bio-Rad). The protein was diluted in buffer $Q_A$ to reach a final salt concentration of 50 mM NaCl before injection onto a 5 mL HiTrap Q HP column (Cytiva), pre-equilibrated in buffer $Q_A$. The flow through was collected, concentrated, and injected onto a HiLoad S75 16 600 column (Cytiva), pre-equilibrated in 50 mM Tris 7.4, 100 mM NaCl, 2% glycerol, 1 mM TCEP. Fractions containing the desired protein were pooled, concentrated and stored at -70 °C.

For spMSP1D1 purification, the clarified lysate was loaded onto a HisTrap 5 mL FF column (Cytiva) pre-equilibrated in 50 mM Tris pH 8.0, 400 mM NaCl, 5% glycerol, 5 mM imidazole, and 2 mM DTT. The column was washed with 10 column volumes of the same buffer containing 20 mM imidazole, and the protein was eluted using a step gradient to 500 mM imidazole. The sample was dialyzed overnight against 50 mM Tris pH 8.0, 100 mM NaCl, 5% glycerol, and 1 mM DTT, while simultaneously removing the His tag using 3C protease (purified in-house). The dialyzed sample was passed over a second HisTrap 5 mL FF column to remove the cleaved tag and protease. The flow-through was subjected to anion-exchange chromatography using a HiTrap Q HP 1 mL column (Cytiva), followed by size-exclusion chromatography using a HiLoad Superdex 200 16/600 column equilibrated in 50 mM Tris pH 8.0, 100 mM NaCl, 5% glycerol, and 1 mM TCEP. Fractions containing the desired protein were pooled, concentrated, and stored at −70 °C.

#### *In Silico* AlphaFold Modeling

Default AlphaFold 3 predictions of PDK1 orthologs were performed on the AlphaFold server without template exclusion and without custom MSA. All remaining predictions were performed on the Life Science Compute Cluster (LiSC) of the University of Vienna.

##### *Customized AlphaFold 3 predictions*

For modeling with custom MSAs, AlphaFold 3 (v3.0.3) was run in inference-only mode without inclusion of structural templates. All custom MSAs were generated with MAFFT (v7.526) using default settings and automatic algorithm selection mode. The resulting alignments were converted into an a3m format and insertions were removed to leave an ungapped query sequence as required by AlphaFold. Sequences for the MSAs were obtained in different ways as described below.

For predictions with varying sequence depth, human PDK1 (UniProt O15530) was subjected to a BLASTP search (BLAST+ v2.17.0) against the UniRef90 database with a target size of 40000 search hits and the E-value threshold set to 10. Hits were ranked by E-value and redundant entries corresponding to the same UniRef90 cluster identifier were removed by retaining only the highest-ranking hit. To generate MSAs with varying sequence depths, subsets containing the top N (N = 10, 50, 100, 200, 500, 1000, 2000, 5000, 10000, 20000 and 35000) sequences based on E-value score were generated and each individually aligned using MAFFT as described above.

For predictions with only true PDK1 orthologs, UniProtKB sequences were filtered for entries containing both a kinase domain (IPR000719) and a PDK1-type PH domain (IPR033931) as defined by InterPro accessions. The curated list was aligned using MAFFT.

For predictions with ligands, the MSA containing only true PDK1 orthologs was used and the json input file was modified to include the ligand inositol(1,3,4,5)-tetrakisphosphate (CCD code 4IP). For predictions with Hyg8[3] the SMILES string "O=C(O[C@H]1[C@@H](OP(=O)([O-])[O-])[C@H](OP(=O)([O-])[O-])[C@@H](OP(=O)([O-])[O-])[C@H](OP(=O)([O-])[O-])[C@H]1OP(=O)([O-])[O-])c1ccccc1" was used.

##### *InterPro Annotation Analysis*

To analyze domain compositions, each sequence set was subjected to UniProt ID mapping and corresponding InterPro annotations were retrieved. The presence or absence of the of protein kinase domain (IPR000719), PDK1-type PH domain (IPR033931) and AGC-kinase C-terminal (IPR000961) was used to classify sequences into four categories: true PDK1 orthologs (IPR000719 and IPR033931 present), other AGC kinases (IPR000719 and IPR000961 present, but IPR033931 absent), other non-AGC kinases (IPR000719 present, but IPR000961 and IPR033931 absent), and non-kinases (IPR000719 absent). Analysis was performed in RStudio.

#### AlphaLink Predictions

*In silico* AlphaFold predictions with distance restraints were performed using AlphaLink2 on ColabFold[4]. Default settings were used and experimental distance restraints were derived from BS3 cross-linking mass spectrometry data. For predictions of monomeric $PDK1^{FL}$ WT, the five most abundant interdomain crosslinks were used as intrachain distance restraints: 173-465, 293-495, 304-512, 169-467 and 173-467. For predictions of dimeric $PDK1^{LKD}$ WT, the four most abundant dimer-specific crosslinks were used as interchain distance restraints: 120-173, 120-169, 257-296, 86-120, 257-293 and 235-304. An equal false discovery rate (FDR) of 0.1 was assigned to each crosslink pair.

#### Preparation of Nanodiscs and Reconstitution of PDK1:Nanodisc Complexes

##### *Nanodisc Preparation*

Nanodiscs were prepared as previously reported[5]. Lipids were purchased from Avanti Polar Lipids. Chloroform stocks of cholesterol (5 mg/mL), DOPC (5 mg/mL), DOPS (10 mg/mL), and DOPE (5 mg/mL) were prepared. $PIP_3$ was solubilized in a chloroform:methanol:water (1:2:0.8) mixture. The lipids were combined in a borosilicate glass tube (Duran) at the following molar ratios: 20% cholesterol, 15 % DOPS, 20% DOPC, 35% DOPE and 10% $PIP_3$. For lipid compositions containing lower $PIP_3$ concentrations, the $PIP_3$ fraction was compensated for by increasing the DOPC fraction accordingly. Lipid films were generated by evaporating the solvent under a stream of nitrogen, followed by further drying under vacuum for 2 h at room temperature. The lipid films were rehydrated in buffer A (50 mM Tris pH 8, 100 mM NaCl, 1 mM TCEP). The resulting lipid suspension was subjected to five freeze-thaw cycles using liquid nitrogen, with vortexing and sonication between cycles. Sonication was performed using a Bandelin Sonorex Digiplus sonicator at 90% power for 5 min at room temperature. The suspension was supplemented with DDM to a final concentration of 0.5 % (w/v) and incubated for 1 h at room temperature. Buffer A and spMSP1D1 were subsequently added to obtain a final DDM concentration of 0.1% (w/v) and a molar ratio of spMSP1D1 to total lipid of 1:60. The mixture was incubated on ice for 1 h. BioBeads SM-2 Absorbents (BioRad #1523920) prewashed sequentially in methanol, ethanol, water and buffer A, were added to the mixture to remove the detergent. The sample was incubated overnight at 4 °C under constant rotation. The resulting nanodiscs were concentrated and buffer exchanged into buffer A using 0.5 mL Amicon® centrifugal filters with a 10 kDa molecular weight cut-off (Millipore). Aggregates were removed by filtration through a Spin-X® centrifuge tube filter (Corning). The resulting crude nanodisc preparations were stored at 4 °C until further use.

##### *Monitoring of PDK1:Nanodisc Complex Formation*

A-SEC was performed using a Superose 6 3.2/300 column (Cytiva) equilibrated in buffer A (50 mM Tris pH 8, 150 mM NaCl, 1 mM TCEP) to monitor nanodisc assembly and PDK1:nanodisc complex formation. The following samples were analyzed individually: purified spMSP1D1, the crude nanodiscs preparations, purified $PDK1^{FL}$ WT, and crude mixtures of $PDK1^{FL}$ WT bound to nanodiscs. For PDK1:nanodisc complex formation, the crude nanodisc preparations containing 10% $PIP_3$ in buffer A (50 mM Tris pH 8, 100 mM NaCl, 1 mM TCEP) were mixed with purified $PDK1^{FL}$ WT at a molar ratio of 1:4 and incubated for at least 30 min at room temperature. The mixture was centrifuged at 21,000 x *g* for 10 min at 4 °C and analyzed by A-SEC as described above. Fractions were analyzed by SDS-PAGE and mass photometry.

#### Grating-coupled Interferometry

Grating-coupled interferometry was performed on a Creoptix™ WAVEdelta system (Malvern Panalytical) operated at 25 °C with a 4PCP chip (Malvern Panalytical) conditioned following the manufacturer’s instructions. An anti-histidine antibody (His Capture Kit, Cytiva) was immobilized in all channels by amine coupling. Briefly, the surfaces were activated by injection of EDC and NHS, followed by injection of the antibody (30 μg/mL) diluted in immobilization buffer (10 mM sodium acetate pH 4.5) at a flow rate of 10 μL/min. After immobilization, the chip surface was blocked with 1 M ethanolamine-HCl pH 8.0 and equilibrated in running buffer (50 mM HEPES pH 7.6, 100 mM NaCl, 1 mM TCEP, 0.005% Tween-20) that served throughout the entire experimental period.

His-tagged nanodiscs containing 10% $PIP_3$ were captured in the measurement channel, while nanodiscs lacking $PIP_3$ were captured in the reference channel. Nanodisc capture was performed at a concentration of 10 nM in running buffer and a flow rate of 10 μL/min, with a target surface mass of 100 $pg/mm^2$. Following capture, a startup cycle was performed using running buffer at a flow rate of 30 μL/min, with injection and dissociation durations of 60 s and 120 s, respectively. Running buffer was subsequently injected as a blank at a flow rate of 20 μL/min, with an injection duration of 800 s and a dissociation duration of 2000 s. Sample injection of $PDK1^{FL}$ WT was performed by applying the same conditions as the blank. After each sample measurement, the captured nanodiscs were removed by two injections of regeneration buffer (10 mM glycine-HCl, pH 1.5), followed by two startup cycles in running buffer.

$PDK1^{FL}$ WT was injected at different concentrations (1000, 500, 200, 175, 150, 100, 75, 50, and 25 nM) in running buffer. For each concentration, fresh nanodiscs were captured, followed by a startup cycle, blank injection, and sample injection as described above. Sensorgrams are buffer and reference subtracted. For determination of the affinity, the signal at equilibrium (768.4 s) after start of sample injection) was plotted against the corresponding injected concentration of $PDK1^{FL}$ WT. Binding curves were fitted using a specific binding model with Hill slope and offset to estimate binding affinities.

#### Steered Molecular Dynamics Simulations and Umbrella Sampling

The model of the autoinhibited conformation of $PDK1^{FL}$ WT (73-556) derived from the customized AlphaFold prediction was used as a starting structure. Protonation states were assigned at pH 7.4 using PROPKA3. The system was prepared in GROMACS (v2025.4) with the AMBER99SB-ILDN[6] force field and TIP3P water model. The protein was solvated with 62,778 water molecules in a dodecahedral box with dimensions of 14.145 x 14.145 x 10.002 nm. The system was neutralized and supplemented with 150 mM NaCl, resulting in 181 $Na^+$ and 181 $Cl^-$ ions and a total of 196,542 atoms. Following energy minimization using the steepest-descent algorithm for up to 50,000 steps, the system was equilibrated for 200 ps under NVT conditions and for 1 ns under NPT conditions at 300 K and 1 bar.

##### *Steered Molecular Dynamics Simulation*

A single steered molecular dynamics simulation (SMD) was performed using the equilibrated $PDK1^{FL}$ WT structure to generate an opening pathway from the autoinhibited conformation. The distance between the $C\alpha$ atoms of G278 on the kinase domain and G468 on the PH domain was used as the reaction coordinate. The distance was increased over 5 ns using a pulling rate of 0.0003 nm $ps^{-1}$ and a harmonic force constant of 1000 kJ $mol^{-1}$ $nm^{-2}$. The separation increased from 0.412 to 1.832 nm.

##### *Generation of Umbrella Sampling Windows*

22 configurations were extracted along the SMD trajectory to generate the umbrella sampling windows. The target umbrella sampling positions were spaced at 0.1 nm intervals, from 0.45 to 1.95 nm, with additional targets at 0.60, 0.70, 0.80, and 0.90 nm. For each target, the SMD frame with the closest instantaneous G278-G468 distance was selected. Harmonic restraints with a force constant of 1000 $mol^{-1}$ $nm^{-2}$ were applied at the target distance of the window. A higher force constant of 4000 kJ $mol^{-1}$ $nm^{-2}$ was applied to windows in steep transition regions (0.60, 0.70, 0.80, and 0.90 nm).

$PDK1^{FL}$ A277V umbrella sampling windows were generated by mutating the corresponding WT window configurations. For each window, the $PDK1^{FL}$ WT coordinates were extracted and A277 was replaced by a valine. The topology of the mutated protein from each window was regenerated with the AMBER99SB-ILDN force field and TIP3P water model. The systems were solvated independently and neutralized with NaCl at a final concentration of 150 mM. Energy minimization was performed following the same protocol as WT. Each window was equilibrated under restrained NVT and NPT conditions for 100 and 200 ps, respectively. During both equilibrations, the umbrella restraint was active at the realized G278-G468 distance of the corresponding WT seed configuration. This allowed the introduced valine side chain and its local environment to relax while maintaining the system near the corresponding position along the trajectory of the opening of the autoinhibited conformation.

##### *Umbrella Sampling Production Simulations and Potential of Mean Force Reconstruction*

Each $PDK1^{FL}$ WT and A277V window was simulated for 15 ns under NPT conditions at 300 K and 1 bar, with the harmonic restraint held stationary at the target G278-G468 distances. Velocities were independently generated for each window at 300 K. The reaction coordinate and pulling force were recorded every 1 ps. The resulting trajectories were analyzed using the weighted histogram analysis method (WHAM) in GROMACS. The first 2 ns of each trajectory were discarded, and the potential of mean force (PMF) was reconstructed using 200 bins and 100 bootstrap samples to estimate the uncertainty. The PMFs were expressed in kcal $mol^{-1}$ and referenced to the closed-state minimum.

#### Molecular Dynamics Simulation of PH domain Membrane Binding

Input files for molecular dynamics simulations using GROMACS were prepared using the membrane builder tool on CHARM-GUI[7]. The structure of the PH domain was obtained from the PDB entry 1W1H[8] (residues 406-556) and translated by 60 Å along the Z-axis to position it away from the membrane and allow spontaneous membrane binding. A lipid bilayer with symmetric leaflets containing 180 lipids comprised of DOPC (25%), DOPS (15%), DOPE (35%), cholesterol (20%), and POPI35 (5%) was built. POPI35 represents $PIP_3$ with a net charge of -6. The system was solvated with 43,957 TIP3P water molecules and neutralized with $Na^+$ and $Cl^-$ ions with a final NaCl concentration of 150 mM. The final system contained 177,000 atoms in a rectangular box with 105.4 x 105.4 x 170.0 Å dimensions. All molecules were described by the CHARMM36m force field[9] and the CHARMM-TIP3P water model. All following steps were performed in GROMACS (v2026.0-foss-2025b-CUDA-12.9.1). Energy minimization was performed using the steepest-descent algorithm for 5,000 steps, followed by six equilibration steps according to the standard CHARMM-GUI protocol. During equilibration, positional restrains on the protein backbone, side chains, lipids, and lipid dihedral restraints were gradually reduced over a total equilibration time of 1.875 ns. Production simulations were performed in the NPT ensemble for 470 ns with a 2-fs integration timestep. Temperature was maintained at 303.15 K using the velocity-rescaling thermostat. Pressure was maintained at 1 bar using the C-rescale barostat with semi-isotropic pressure coupling. Bonds involving hydrogen atoms were constrained using LINCS. Long-range electrostatic interactions were calculated using the particle-mesh Ewald method with a real-space cutoff of 1.2 nm. Van der Waals interactions were treated using a force-switching function between 1.0 and 1.2 nm. The Verlet neighbour list was updated every 20 steps, and centre-of-mass motion was removed every 100 steps separately for the solute-membrane and solvent groups. Compressed coordinates were saved every 100 ps. Membrane association of the PH domain was monitored by calculating the distance between $\varepsilon$-nitrogen of K465 and the 3'phosphate of the $PIP_3$ molecule that was finally bound along the trajectory.

#### Cross-linking Coupled to Mass Spectrometry (Continued)

##### *In-gel digestion*

Coomassie-stained gel bands were destained with a mixture of acetonitrile and 50 mM ammonium bicarbonate (ABC). Proteins were reduced with 10 mM dithiothreitol at 56°C, alkylated with 50 mM iodoacetamide at RT in the dark, and digested overnight at 37°C with trypsin (Trypsin Gold, Mass Spectrometry Grade; Promega). Digestion was stopped with 10% formic acid (FA), and peptides were extracted from the gel by sonication once in 5% FA, and 2 more times with 5% FA, 50% ACN.

##### *Liquid chromatography-mass spectrometry analysis*

LC-MS analysis of $PDK1^{FL}$ S241A was performed on an UltiMate 3000 RSLCnano LC system (Thermo Scientific) coupled to an Orbitrap Exploris 480 mass spectrometer (Thermo Scientific). The system was equipped with a FAIMS Pro, a Nanospray Flex ion source (Thermo Scientific), coated emitter tips (PepSep, MSWil), and a Butterfly Portfolio Heater (Phoenix S&T). The trap column was a PepMap Neo C18 5mm × 300 µm, 5 µm particle size (Thermo Scientific) and the analytical column an Acclaim PepMap 100 C18 HPLC Column, 50 cm × 75 µm, 2 µm particle size (Thermo Scientific).

LC-MS analysis of $PDK1^{LKD}$ wt was performed on a Vanquish Neo UHPLC system (Thermo Scientific) coupled to an Orbitrap Eclipse Tribrid mass spectrometer (Thermo Scientific). The system was equipped with a FAIMS Pro interface (Thermo Scientific), a Nanospray Flex ion source (Thermo Scientific), and a Column Heater (IonOpticks) connected to a Heater Controller (IonOpticks).

Peptides were loaded onto the trap using 0.1% TFA as mobile phase and separated applying a linear gradient starting with a mobile phase of 98% solvent A (0.1% FA) and 2% solvent B (80% acetonitrile, 0.08% FA), increasing to 35% solvent B over 120 min at a flow rate of 230 nl/min and 300 nl/min respectively. The analytical column was heated to 30 °C and 50 °C respectively. The mass spectrometer was operated in data-dependent acquisition (DDA) mode with FAIMS compensation voltage (CV) set to alternate between -45, -55 and -70 V, with 1 s cycle time per CV. Survey scans were acquired from 375-1600 m/z, with normalized AGC target of 100%, resolution of 60,000. The most intense precursor ions (charge states +3 to +8) were selected for fragmentation using an isolation window of 1.4 m/z. Selected ions were analyzed with a maximum fill time of 200 ms, normalized AGC target of 100%, and resolution of 30,000 after HCD fragmentation with stepped normalized collision energy of 26, 28, 30%. Monoisotopic precursor selection (MIPS) was set to “peptide” mode, the intensity threshold to 2.5E4, and selected precursors were dynamically excluded for 30 seconds with isotope exclusion enabled.

The RAW MS data were analyzed with MaxQuant (2.1.4.0)[10] or FragPipe (23.1, MSFragger (4.3)[11] , IonQuant (1.11.11)[12], and Philosopher (5.1.2)[13] ). Cleavage specificity was set to Trypsin/P, with two missed cleavages allowed. A mass of 57.02146 (carbamidomethyl) was used as fixed cysteine modification; methionine oxidation, and protein N-terminal acetylation were specified as variable modifications. MS2 spectra were searched against the *S. frugiperda* reference proteome from Uniprot (release 2021_04 or 2026_01), concatenated with a database of common laboratory contaminants (release 2025_01, https://github.com/maxperutzlabs-ms/perutz-ms-contaminants) and additional protein sequences corresponding to target constructs.

To identify cross-linked peptides, the raw files were converted into mgf format using msConverter (https://proteowizard.sourceforge.io/) and searched using pLink software (2.3.1 or 3.0.17)[14] against the sequences of the top 10 ($PDK1^{FL}$ S241A) or top 5 ($PDK1^{LKD}$ wt) non-contaminant proteins from the database search sorted by spectral count. BS3 was selected as the cross-linking chemistry. Carbamidomethyl on Cys was set as fixed, oxidation of Met, and protein N-terminal acetylation as variable modifications. Enzyme specificity was selected according to the protease used for digestion with 4 missed cleavages. Search results were filtered for e-value < 0.001. Cross-link maps were generated in xiVIEW (http://xiview.org).

#### Mass Photometry

Protein samples were either measured directly after gel filtration or otherwise spun down at 21,000 x *g* and 4 °C for 10 min. Buffer (50 mM Tris pH 7.4, 100 mM NaCl, 1 mM TCEP) was prepared freshly every time and pressed through a 0.21 µm syringe-filter prior use. Measurements were recorded for 60 s at concentrations of 10 to 80 nM using a $Two^{MP}$

mass photometer (Refeyn). Data were analyzed in Discover MP (Refeyn) and contrast-to-mass calibration curves for calculating protein masses were generated with the NativeMark Protein Standard (Invitrogen). Typical protein concentrations were in the range of 10 to 50 nM.

#### Small-Angle X-ray Scattering Measurements

SEC-SAXS data for $PDK1^{FL}$ A277V was collected at beamline BM29 of the European Synchrotron Radiation Facility (ESRF), Grenoble, France. The sample was injected at a concentration of 4 mg/mL onto an Agilent Bio SEC 300 column equilibrated in 20 mM HEPES pH 7.4, 150 mM NaCl, 1 mM TCEP. Scattering images were recorded at 1 s intervals. Two-dimensional detector images were integrated into one-dimensional scattering profiles at the beamline. Data processing was performed using the ATSAS software package (v4.1.4). The elution profile was inspected using CHROMIXS to identify sample and suitable buffer frames. Sample averaging and buffer subtraction were performed using PRIMUS. The radius of gyration ($R_g$) and forward scattering intensity ($I(0)$) were determined by Guinier analysis using AUTORG. The pair-distance distribution function (P(r)), and maximum particle dimension ($D_{max}$) were determined using DATGNOM, with the Guinier-derived $R_g$ as an input parameter and automatic determination of $D_{max}$.

For model comparison to $PDK1^{FL}$ WT, previously published SEC-SAXS data from Levina et al.[1] were reprocessed using the same workflow. Experimental scattering curves were compared to theoretical scattering curves calculated from the autoinhibited model using CRYSOL[15].

#### Differential Scanning Fluorimetry

Differential scanning fluorimetry measurements were performed on an iQ5 Multicolor Real-Time PCR machine (BioRad). SYPRO Orange (Life Technologies) was added to the 0.1 mg/mL protein at a final concentration of 1x. Fluorescence was recorded while increasing the temperature from 15 °C to 95 °C in 0.5 °C increments. The melting temperature was determined from the local minimum of the negative first derivative of the fluorescence signal as a function of temperature. To assess the effect of nucleotide binding on thermal stability in $PDK1^{LKD}$ and $PDK1^{SKD}$ constructs, measurements were performed in buffer supplemented with 2 mM $MgCl_2$ and varying ATPγS concentrations (0 to 1 mM).

#### Proximity-labeling coupled mass spectrometry (continued)

##### *On-bead digest*

Beads were resuspended in 50 µl 1 M urea, 50 mM ABC. Dithiothreitol (DTT, 250 mM stock solution in $dH_2O$) was added to a final concentration of 10 mM and let react for 30 minutes at RT. Reduced thiols were alkylated by adding iodoacetamide (500 mM stock solution in $dH_2O$) and let react for 30 min at RT in the dark. Residual iodoacetamide was quenched for 10 min with half the amount of DTT used in the reduction step. 150 ng of trypsin was added and incubated at RT for 90 min. Supernatants were transferred to a new tube, beads were rinsed with 30 µl 1 M urea, 50 mM ABC, and combined with the pre-digest. Digestion was continued off beads adding another 150 ng trypsin and incubating at 37 °C overnight. Digestion was stopped by adding 10% TFA to a final concentration of 0.5%. The peptides were desalted on MCX plates (Waters) according to the manufacturer’s protocol.

##### *Liquid chromatography-mass spectrometry analysis*

LC-MS analysis was performed on a Vanquish Neo UHPLC system (Thermo Scientific) coupled to an Orbitrap Astral mass spectrometer (Thermo Scientific). The system was equipped with a Nanospray Flex ion source (Thermo Scientific), and a Column Heater (IonOpticks) connected to a Heater Controller (IonOpticks). Peptides were loaded onto a trap column (PepMap Neo C18 5mm × 300 µm, 5 µm particle size, Thermo Scientific) using 0.1% TFA as mobile phase, and separated on an analytical column (Aurora Ultimate XT C18, 25 cm × 75 µm, 1.7 µm particle size, IonOpticks), applying a linear gradient starting with a mobile phase of 98% solvent A (0.1% FA) and 2% solvent B (80% acetonitrile, 0.08% FA), increasing to 35% solvent B over 60 min at a flow rate of 300 nl/min. The analytical column was heated to 50°C.

The mass spectrometer Orbitrap Astral was operated in data-independent acquisition (DIA) mode. Survey scans were acquired from 380-980 m/z, normalized AGC target of 300%, resolution of 240,000 in the orbitrap with a maximum 5ms injection time. In total, 149 MS2 spectra were acquired across a mass range of 380.4-980.7 m/z using an isolation window of 4 m/z with 0 m/z overlap between windows. Window placement optimization is on. Selected ions were analyzed using a maximum injection time of 5ms, normalized AGC target of 500% after HCD fragmentation with normalized collision energy of 25% in the Astral detector. MS2 scan range is 150-2000. The loop control is time with a 0.6 s cycle.

MS raw data were processed with Spectronaut (21.0, Biognosys). The library-free DirectDIA+ workflow was employed for analysis of the raw files, searching against the *H. sapiens* 1 protein per gene reference proteome from Uniprot (Proteome ID: UP000005640, release 2026.01), concatenated with a database of common laboratory contaminants (release 2026.01, https://github.com/maxperutzlabs-ms/perutz-ms-contaminants), and sequences of the PDK1 variants. The cleavage specificity was set to full trypsin specificity (Trypsin/P), with two missed cleavages allowed. Carbamidomethyl was used as fixed cysteine modification; methionine oxidation and protein N-terminal acetylation were specified as variable modifications. Cross-run normalization was disabled, and all other settings were used at their default values.

##### *Post-processing with our in-house pipeline*

Computational analysis was performed using Python and the Python library MsReport (version 0.0.31; source code: https://github.com/hollenstein/msreport)[16]. Only non-contaminant proteins identified with a minimum of two peptides and quantified in at least two replicates of one condition were considered for further analysis. LFQ protein intensities were log2-transformed and normalized across samples using mode normalization from MsReport, which involves calculating log2 protein ratios for all pairs of samples and determining normalization factors based on the modes of the resulting ratio distributions. Missing values were imputed by drawing random values from a normal distribution. The parameters of this distribution were calculated per sample from the standard deviation and median of the observed log2 protein intensities ($\mu$ = median sample LFQ intensity – 1.8 standard deviations of the sample LFQ intensities, $\sigma = 0.3 \times$ standard deviation of the sample LFQ intensities). iBAQ intensities were calculated by dividing protein intensities by the number of theoretically observable tryptic peptides between 7 and 30 amino acids. Statistical analysis was performed using the linear models for microarray analysis (limma) v.3.54.2[17] package in R. Moderated *t*-statistics were calculated using the limma-trend method. Multiple testing correction was applied using the Benjamini–Hochberg method.

##### *Data Analysis and visualization*

Only non-contaminant proteins quantified with a minimum of three peptides in each replicate were considered for further analysis. Differential protein enrichment of PDK1 constructs over the negative control was assessed based on the $\log_2$ fold change ($\log_2$FC) and adjusted *p*-values. Enrichments were identified by applying a symmetric curved threshold to the volcano plot, defined by the function $y = 0.02 + \frac{1}{(|x| - 0.3)}$ , where x represents the $\log_2$FC and y the $-\log_{10}$(*p*-value). Only proteins exceeding the threshold and having an absolute $\log_2$FC greater than 0.3 were considered enriched. Gene Ontology (GO) over-representation analyses were performed in RStudio (v2024.04.2+764) with the clusterProfiler package (v4.12.6)[18] and the org.Hs.eg.db annotation database (v3.19.1). All proteins remaining after filtering for the enrichment criteria were used as the background universe. *P*-values were adjusted using the Benjamini-Hochberg method, with significance thresholds of 0.05 for both adjusted *p*-values and *q*-values. Redundant GO terms were reduced using the simplify function with the similarity cut-off set to 0.7, retaining the terms with the lowest adjusted *p*-values.

For cellular component annotation analysis comparing $PDK1^{FL}$ WT and $PDK1^{FL}$ A277V, Gene Ontology cellular component (GO CC) annotations for each quantified protein in the dataset were retrieved from the UniProt database. The GO CC annotations were used to assign proteins to selected cellular compartments, including cytosol, nucleoplasm, nucleus, plasma membrane, cell surface, focal adhesions, cytoskeleton, endosomes, mitochondria, endoplasmic reticulum, Golgi apparatus, ribosomes and proteasome complex. For each compartment, the median $\log_2$FC ($PDK1^{FL}$ A277V over $PDK1^{FL}$ WT) was calculated based on proteins assigned to the according cellular compartment.

#### Hydrogen-Deuterium Exchange coupled to Mass Spectrometry (continued)

##### *Liquid chromatography-mass spectrometry analysis*

For analysis, samples were thawed with 50 µL of ice-cold quench buffer and immediately injected onto a pepsin column (Waters® Enzymate™ BEH (2.1 × 30 mm), operated at 10 °C) coupled to a peptide trap column (Shim-pack GISS-HP(G) C18 (2.1 × 10 mm)) using a Shimadzu Nexera HPLC system (cooled to 0.5 °C). The contact time with the pepsin column was determined by a flow rate of 0.3 mL/min and the resulting peptides were separated using a 4.25-min acetonitrile gradient (10-45%) containing 0.6% formic acid.[19] Eluted peptides were detected on a quadrupole time-of-flight mass spectrometer equipped with an electrospray ionization source (Bruker impact II). Additionally, $PDK1^{FL}$ WT was subjected to MS/MS analysis to validate assigned changes in deuterium uptake to regions of interest

##### *Data Analysis and visualization*

Data analysis was performed in Hexicon 2[20]. Peptides were assigned by matching their mass-to-charge ratios to theoretical peptides generated based on predicted pepsin cleavage probabilities. Peptides with ambiguous assignments were filtered and/or excluded from further analysis. The built-in deuterium distribution estimation algorithm was applied, and peptides were manually inspected to exclude peptides exhibiting discontinuous or otherwise irregular deuterium distributions.

#### Intact mass spectrometry

LC-MS analysis was performed on a Vanquish™ Horizon UHPLC system (Thermo Scientific) coupled to a Synapt G2-S*i* mass spectrometer (Waters) equipped with a ZSpray ESI source (Waters). Up to 1 pmol of protein in 2 µl solution were loaded to a BioResolve Polyphenyl mAb (450 Å, 2.7 µm, 2.1 mm × 150 mm; Waters) with a working temperature of 50 °C, 0.1% formic acid (FA) as solvent A, 100% acetonitrile (ACN), 0.08% FA as solvent B. Proteins were separated on a 6 min step gradient from 15% to 80% solvent B at a flow rate of 250 µl/min. The mass spectrometer was operated in resolution mode, the capillary voltage was set to 2 kV, the source temperature was 120 °C, the desolvation temperature 400 °C. Data were recorded with MassLynx V4.2 (Waters) and calibrated by the lockmass of Glu-Fibrinopeptide B. Raw data were analyzed using the MaxEnt 1 process to reconstruct the uncharged average protein mass.
